# FoxA/PHA-4 drives nutritional lifespan extension paradigms by modulating neuronal lysosome-related organelles

**DOI:** 10.64898/2026.12.02.770793

**Authors:** Sainan Li, Nicole L. Stuhr, Armen Yerevanian, Yifei Zhou, Fasih M. Ahsan, Jen Rotti, Ben Zhou, Lianfeng Wu, Jennifer Wang, Camilla Boschian, Steve Sheridan, Roy Perlis, Alexander A. Soukas, Sean P. Curran

## Abstract

Metabolic and nutritional interventions extend lifespan through diverse pathways, but whether these responses converge on a common effector is unclear. Here we identify neuronal PHA-4/FoxA-dependent lysosome-related organelle (LRO) gene expression as a central regulator of longevity in *Caenorhabditis elegans*. Biguanides increased PHA-4 abundance and nuclear localization, enabling direct binding and activation of LRO genes. Genetic disruption of *pha-4* or LRO biogenesis abolished lifespan extension by metformin and phenformin, whereas neuronal *apd-3* expression was sufficient to restore drug responsiveness and extended lifespan. PHA-4 overexpression prolonged lifespan and markedly sensitized animals to biguanide intervention. Epistasis placed the PHA-4-LRO axis downstream of AMPK, mitochondrial complex I, mTORC1 and SKN-1, and demonstrated essentiality for longevity from dietary restriction. Metformin additionally induced FOXA1/2 and AP3D1 in differentiated human neuronal cell cultures. Thus, neuronal PHA-4/FoxA couples nutritional and metabolic stress to endolysosomal remodeling, revealing a shared control point for organismal longevity across species.

## INTRODUCTION

The natural aging process involves the progressive deterioration of biological functions and the development of aging-related diseases such as metabolic abnormalities (type 2 diabetes (T2D)^1,2^), cardiovascular diseases^3,4^, cancer^5,6^, and neurodegenerative disorders (Alzheimer’s and Parkinson’s disease)^7,8^. Aging is a major risk factor for numerous diseases and mortality, and accumulating evidence suggests that the aging process can be modulated through genetic^9^, lifestyle^10,11^, and pharmacological interventions^12^ to increase healthspan and lifespan across species. Metformin, the most widely used, first-line medication prescribed for T2D treatment^13^, has also been shown to attenuate the hallmarks of aging, demonstrating protective effects against several age-related diseases^14,15^.

Metformin is a biguanide-class antihyperglycemic drug that primarily lowers blood glucose levels by suppressing hepatic glucose production and improving peripheral insulin sensitivity^16–18^.

These effects are mediated, at least in part, by alterations in mitochondrial energy metabolism and AMP-activated protein kinase (AMPK) signaling. Metformin also exhibits pleotropic effects through AMPK activation, which modulates the mTOR pathway, reduces oxidative stress, and promotes autophagy^19,20^. Beyond its established role in managing T2D, metformin also displays antiviral^21^, anti-inflammatory^22^, and antioxidant^23^ properties and its use has been documented in cancer^24^. More recently, studies have demonstrated metformin’s ability to increase lifespan and healthspan across model organisms from worms^25^ to mice^26^, and monkeys^14^.

The biguanide derivatives metformin and phenformin share a similar mode of action, but phenformin exhibits characteristics of enhanced potency given that it is less polar and more lipid soluble due to its terminal nitrogen atom being substituted with a 2-phenylethyl group^27,28^.

Higher solubility is associated with a greater affinity for mitochondrial membranes^28^ and organic cation transporters^29–31^, therefore being more readily transported into cells. The downside of phenformin is the higher risk of lactic acidosis related to this ability to more freely enter cells^32–34^. This ability may also position phenformin as a more potent anticancer and prolongevity agent.

Biguanides’ action in longevity is multifaceted due to its ability to target various hallmarks of aging including mitochondrial dysfunction^35–37^, dysregulated nutrient signaling^12,38^, inflammation^39^, and altered epigenetics^40,41^. The mode of action involves preferentially binding the inactive state of mitochondrial complex I, disrupting the electron transport chain and subsequently affecting cellular energy metabolism^42–44^. This inhibition activates adenosine-monophosphate-activated protein kinase (AMPK)^45,46^ and inhibits the mechanistic target of rapamycin complex 1 (mTORC1)^25,47,48^, both of which contribute to favorable effects of metformin and its sister biguanides. Beyond the mechanisms described above, biguanides influence other pathways implicated in longevity and aging. In *C. elegans*, SKN-1/Nrf2 (nuclear-factor-erythroid 2-related factor 2)^25^, the nuclear pore complex (NPC)^49^, bacterial metabolism^50,51^, ether lipid biosynthesis^52^, and lysosomal pathways^20,53^ have been invoked in cellular responses to biguanides in aging.

Metformin coordinates mTORC1 inhibition and AMPK activation at least in part through the lysosomal pathway^53^. The lysosomal membrane is involved in mTORC1 activation and participates in the cellular response to changes in nutrients and growth conditions^54^. The catabolic functions of lysosomes are complemented by cell type-specific subcellular compartments called lysosome-related organelles (LROs)^55^. LROs mature from precursors by acquiring specialized cargos specific to downstream functions. In *C. elegans*, gut granules are the best-characterized LROs, that perform non-degrative roles including promoting organismal defenses against various stressors^56,57^. Cellular biogenesis of LROs requires many components including BLOC-1^58^, HOPS^59^, AP-3 complexes^60^, LYST^61^, and GLO-1^60^. Of these, the AP-3 complex mediates protein trafficking from conventional endosomes to LROs after assembly of its hetero-tetrameric structure encoded by the genes *apd-3, apb-3, apm-3,* and *aps-3*^62^. LROs are responsive to aging^63^ and activity changes in the presence of biguanides^53^.

A master regulator of metabolism, mTORC1 regulates cell growth and proliferation in addition to playing a crucial role in autophagy^64,65^ and longevity^66^. A multitude of evidence has shown that the reduction of the downstream target ribosomal protein S6 kinase (*rsks-1*) extends the lifespan of *C. elegans* by inhibiting mTORC1 signaling^67^. Mutations in *rsks-1* reduce protein biosynthesis and require *pha-4* for longevity, suggesting an antagonistic pathway for the regulation of postembryonic development and longevity^68^. PHA-4/FoxA has an essential role in embryonic development of the foregut^69^ and later in life promotes development in addition to regulating glucagon production and glucose homeostasis in response to dietary restriction^70^.

PHA-4/FoxA acts as a sensor of nucleolar stress to bind and transactivate the expression of lipogenic genes, promoting lipid accumulation^71^. Recently, PHA-4 was found to be expressed in and required for the function of distinct types of enteric neurons in the nervous system^72^.

In this study, we show that LROs are essential for metformin and phenformin action in aging and LRO genes are upregulated in response to biguanide treatment. One LRO gene, *apd-3*, was found to be the most induced with biguanide treatment and neuronal expression of *apd-3* controls biguanide-induced lifespan extension. Additionally, *apd-3* was found to work in the same pathway as other previously reported biguanide targets (mitochondrial complex I, mTORC1, NPC, and AMPK). PHA-4 protein directly binds to the promoter regions of LRO genes. Further, biguanides enhance both transcription and translation of *pha-4* suggesting that PHA-4 is a lynchpin governing LRO biology in aging. We go on to show that genetic overexpression of *pha-4* mimics the beneficial effects of biguanides and leads to hypersensitivity to biguanide treatment. Furthermore, our data shows that PHA-4/FoxA is required for a multitude of longevity paradigms including dietary restriction, mTOR inhibition, and electron transport chain inhibition. Taken together, the LRO’s protein trafficking machinery is a principal lifespan determinant and is regulated by the activity of PHA-4 under nutritional and energetic stressors.

## RESULTS

### Lysosome related organelle biogenesis genes are necessary for biguanide-induced lifespan extension in *C. elegans*

We previously found that metformin elicits a dose-dependent decrease in *C. elegans* growth, which we used as a readout for an unbiased, forward genetic RNA interference (RNAi) screen of 1,046 genes^49^. This screen identified acyl-CoA dehydrogenase family member 10 (ACAD10) as having the greatest degree of metformin resistance^49^. To assess pathway components, we created a *CeACAD10* promoter reporter and conducted a forward genetic screen for suppressors, which identified the nuclear pore complex (NPC) as required for the metformin-induced *CeACAD10* expression and growth inhibition^49^. In addition to the NPC, several LRO genes emerged. Following up on these results, we investigated the function of LRO genes in the biguanides-induced pro-longevity effect and found that loss of function in several LRO genes leads to resistance to the lifespan-extension effect of metformin (Fig. 1a-c, Extended Data Fig. 1a,b) and phenformin (Extended Data Fig. 1c-g). Additionally, metformin and phenformin induced the mRNA expression of several LRO genes (Fig. 1d and Extended Data Fig. 1h). Among the genes tested, *apd-3* was found to be the most potent and consistent and was selected for further study.

**Fig. 1.**
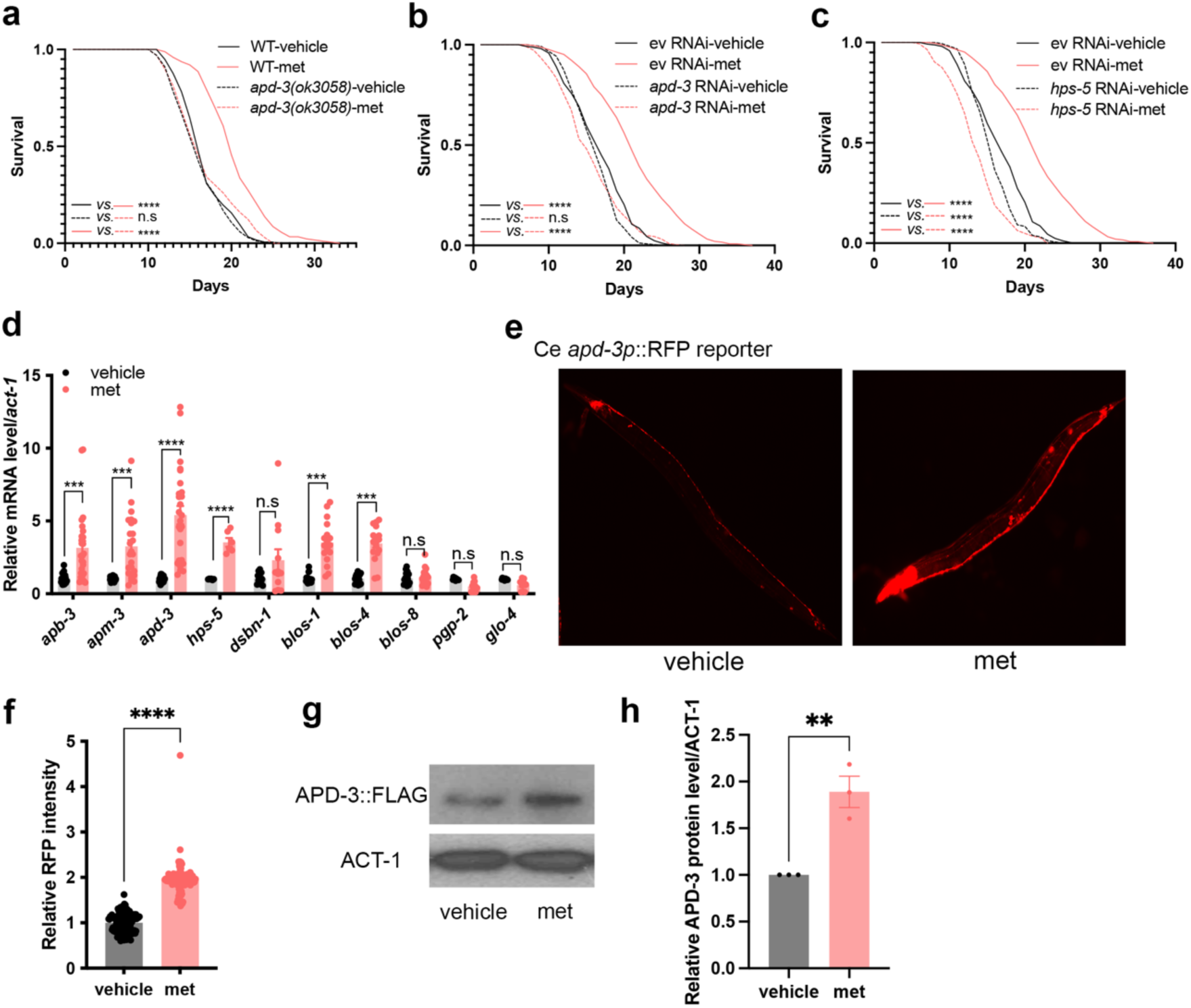
| Metformin extends lifespan by increasing the expression of genes involved in LRO biogenesis. **a-c**, Metformin (50 mM) does not extend the lifespan of *C. elegans* in *apd-3(ok3058)* mutants *or* when fed *apd-3* or *hps-5* RNAi bacteria (log-rank test). **d**, Metformin (50 mM) increases the mRNA expression of genes related to LRO biogenesis (two-way ANOVA). **e-h** Metformin increases the fluorescence of *Ce apd-3p::RFP* promoter reporter and endogenous *C. elegans* APD-3 protein expression (Student’s t-test). Results are representative of 3–14 biological replicates (see also **Table S1** for tabular results and biological replicates). All bars indicate means and SD. *p < 0.05, **p < 0.01, ***p < 0.001, ****p < 0.0001.

To better investigate the function and expression patterns of LRO genes, we constructed an RFP reporter for *apd-3* (*apd-3p::RFP*; Extended Data Fig. 1i) and using CRISPR/Cas9, knocked in a FLAG tag at the C-terminus of native APD-3 (APD-3-FLAG; Extended Data Fig. 1j) in *C. elegans*. Using this new construct, we found that biguanides stimulate *apd-3* promoter activity near the head of the animal and in the nervous system (Fig. 1e,f) and increase total APD-3 protein expression (Fig. 1g,h, Extended Data Fig. 1k,i). Taken together, this suggests that biguanides increase lifespan by upregulating the expression of LRO genes.

### Neuronal APD-3 controls lifespan extension of biguanides in a cell-nonautonomous manner

Since we observed that the *apd-3p::RFP* reporter is predominantly expressed in the nervous system and further activated by biguanide treatment (Fig. 1e), we suspect that the primary site of APD-3 action is in the nervous system, though we do not exclude the possibility that other tissues are also important. To investigate this, we generated ubiquitous (*sur-5p::apd-3*) and neuron-specific (*rgef-1p::apd-3*) rescue strains of APD-3.

We observed that ubiquitous expression of APD-3 in *apd-3* mutants not only restored sensitivity to biguanide treatment but also resulted in increased lifespan compared to wild-type animals (Fig. 2a and Extended Data Fig. 2a). Given that extrachromosomal expression of certain genes is often high-copy, we suspect that the ubiquitous APD-3 rescue strain is overexpressing the gene, leading to lifespan extension effects. Furthermore, neuronal expression of APD-3 in *apd-3* mutants was sufficient to restore biguanide’s lifespan extension effect, suggesting that biguanides extend lifespan through activation of neuronal APD-3. Additionally, these animals lived longer than WT, indicating that overexpression of neuronal APD-3 alone is sufficient to drive lifespan extension (Fig. 2b and Extended Data Fig. 2b).

**Fig. 2.**
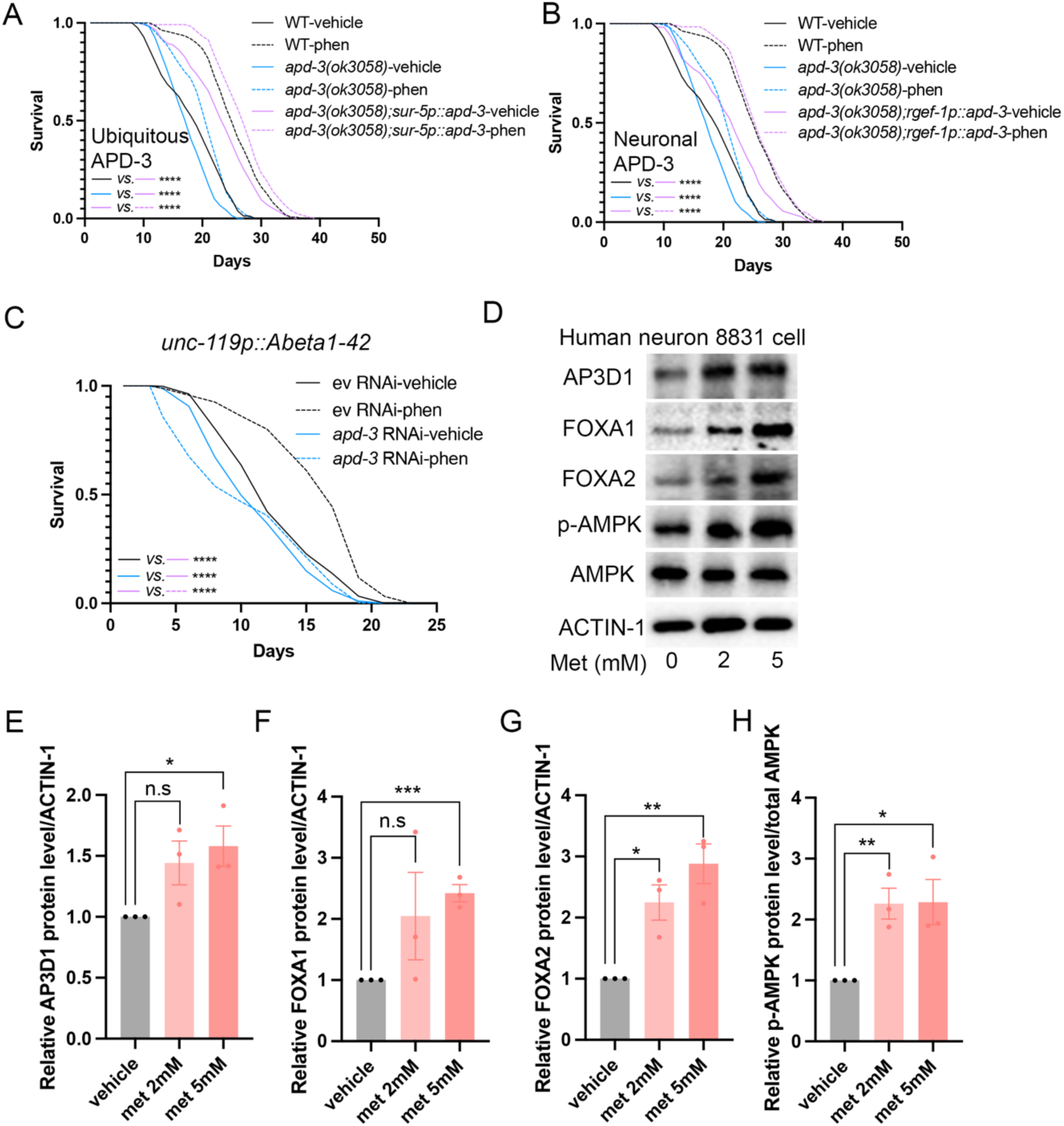
| Neuronal APD-3 controls lifespan extension of biguanides in a cell-nonautonomous manner. **a**, Ubiquitous expression of APD-3 in *apd-3* mutants restores biguanide sensitivity and extends lifespan. **b**, Neuronal expression of APD-3 in *apd-3* mutants restores biguanide-induced lifespan extension. **c**, Biguanides extend the lifespan of *C. elegans* Alzheimer’s disease model, requiring key components of the LRO (*apd-3*). **d-h**, Metformin treatment significantly increases expression of human ortholog of APD-3 AP3D1 (**d-e**), human orthologs of PHA-4 FOXA1 (**d,f**) and FOXA2 (**d,g**) and phosphorylated AMPK (**d,h**). Results are representative of 2–4 biological replicates (see also **Table S1** for tabular results and biological replicates). All bars indicate means and SD. *p < 0.05, **p < 0.01, ***p < 0.001, ****p < 0.0001.

To further explore the function of LROs in neurons, we utilized a *C. elegans* Alzheimer’s disease model expressing amyloid-beta (Aβ1-42) and observed that phenformin extended the lifespan of the *unc-119p::Aβ1-42* strain. This suggests that biguanides may prolong lifespan in *C. elegans* with Alzheimer’s disease and that this benefit requires the presence of LRO genes, including *apd-3*, *hps-5*, and the transcription factor *pha-4,* as RNAi of these genes abolishes phenformin’s lifespan extension effect (Fig. 2c and Extended Data Fig. 2c,d).

Now that we have established that the neuronal PHA-4-LRO pathway is necessary for the lifespan-extending effects of biguanides, we next sought to explore the role of this pathway in human neuronal cells. In well-differentiated mixed mature neuronal 8831 and 01-179 cells, we observed that metformin treatment significantly increased the expression of human AP3D1 (the human ortholog of APD-3), as well as FOXA1 and FOXA2 (human orthologs of PHA-4; Fig. 2d-h and Extended Data Fig. 2e-i), indicating conservation of the PHA-4-APD-3 signaling axis.

### Mitochondrial complex I, CeTORC1, the Nuclear Pore Complex, AMP-kinase, and LRO genes function within the same pathway to mediate the response to metformin

To identify the underlying mechanisms involved in the metformin-induced expression of the *apd-3* reporter strain, we exploited the facile *C. elegans* model. To determine whether LRO genes lie in the same pathway with previously reported metformin targets, we examined the effects of targeting mitochondria complex I, CeTORC1, NPC, and AMPK on APD-3 expression. Inhibition of mitochondrial complex I activity with *nuo-6* RNAi in *C. elegans* elevates the *apd-3* promoter reporter and protein expression (Fig. 3a-d). Similarly, inhibition of CeTORC1 activity with *daf-15* and *let-363* RNAi in addition to the *raga-1* loss-of-function mutant in *C. elegans,* activates *apd-3* promoter reporter and APD-3 protein and mRNA expression (Fig. 3c-f, Extended Data Fig. 3a). Furthermore, loss of function of LRO genes using *apd-3* mutants or *hps-5* RNAi blunted lifespan extension effect induced by *nuo-6* RNAi or *raga-1* mutants (Fig. 3g,h, Extended Data Fig. 3b).

**Fig. 3.**
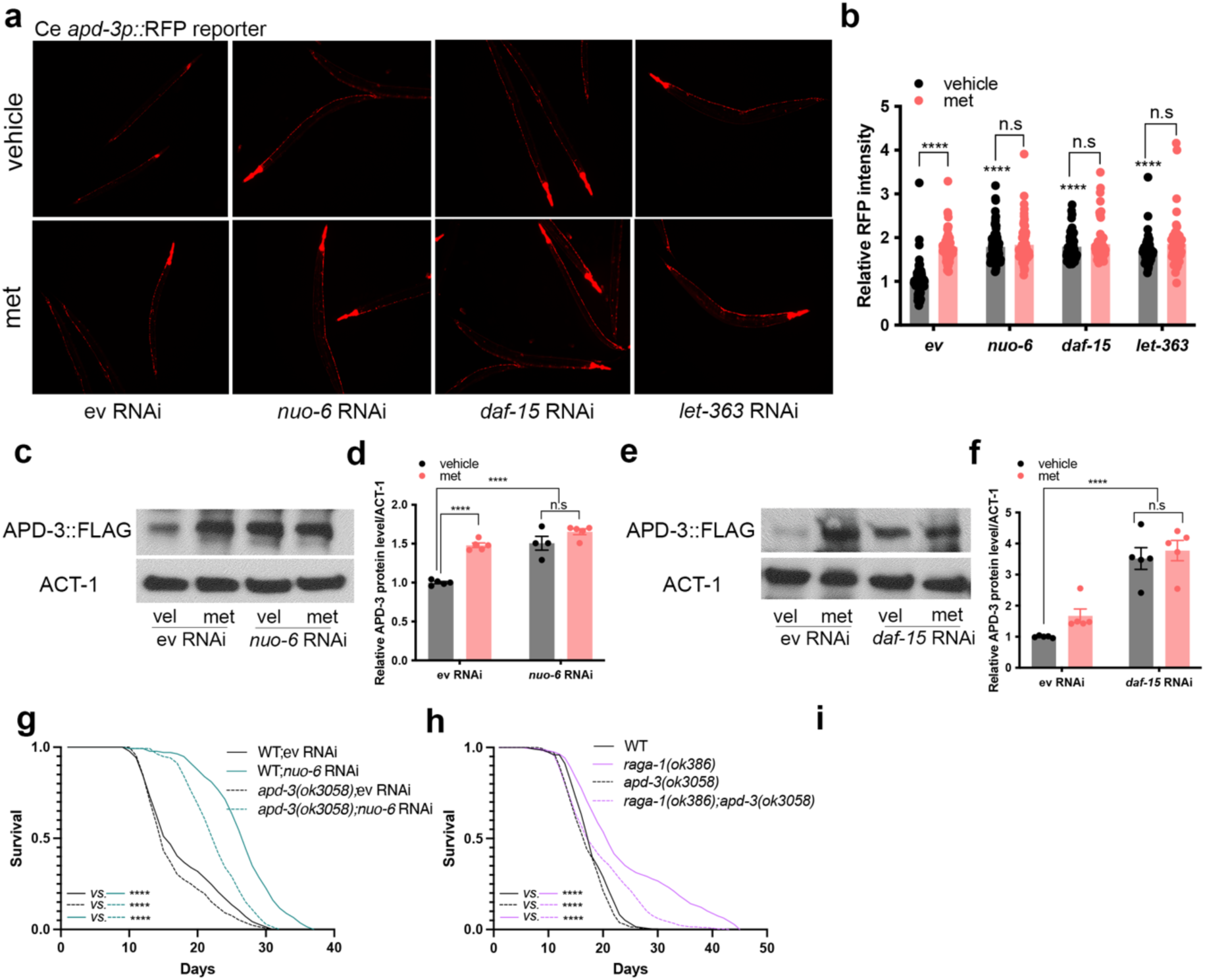
| Mitochondrial complex I, CeTORC1, and LRO genes function in the same pathway to mediate the response to metformin. **a,b**, Genetic deficiencies of mitochondria complex I (*nuo-6*) and CeTORC1 (*daf-15* or *let363*) by RNAi lead to the induction of *Ce apd-3* reporter, and metformin treatment (50 mM) has no additive effect (two-way ANOVA). **c-f**, Metformin treatment (50 mM) and RNAi targeting *nuo-6, daf-15* or *let363* show no additive effect on *Ce* APD-3 protein expression levels as measured by western blot (two-way ANOVA). **g,h**, *apd-3(ok3058)* mutants suppress the pro-longevity effect of inhibiting activity of mitochondria (*nuo-6* RNAi) and CeTORC1 (*raga-1(ok386)*) (log-rank test). Results are representative of 3–5 biological replicates (see also **Table S1** for tabular results and biological replicates). All bars indicate means and SD. ****p < 0.0001.

This suggests that like metformin, lysosome related organelle biogenesis genes are necessary for the lifespan extension induced by inhibition of mitochondria complex I and separately, inhibition of CeTORC1 activity in *C. elegans*.

The NPC and AMPK activity have previously been shown to be essential for metformin’s health benefits in *C. elegans*. Our data indicate that without key NPC genes (*npp-3 and npp-21*) as well as *aak-2*, metformin cannot elevate *apd-3* promoter reporter or protein expression in *C. elegans* (Extended Data Fig. 3c-h). *apd-3* mutants and *hps-5* RNAi also eliminate AMPK activation-induced lifespan extension effect (Extended Data Fig. 3i,j), indicating LRO genes lie downstream of the NPC and AMPK.

### The transcription factor PHA-4/FOXA is required for metformin-induced *Ce apd-3* expression and longevity in *C. elegans*

Given that LRO genes are both transcriptionally and translationally upregulated by biguanides, we next used ModENCODE data to identify the transcription factors that determine transcriptional activity. Analysis of this gene set indicates that ten transcription factors showed significant binding in the proximal promoter of nearly the entire cadre of genes known to be crucial for biogenesis of LRO including *apd-3* and *hps-5*. Among these ten transcription factors, RNAi knockdown of *pha-4*, *skn-1*, *daf-16*, *ceh-30, hlh-1*, *alr-1,* and *eor-1* leads to a decrease in APD-3 protein expression (Fig. 4a); knockdown of *lin-39, mab-5,* and *pes-1* did not change APD-3 protein expression (Fig. 4a). We next checked the *apd-3* reporter for transcriptional changes and found only RNAi targeting *pha-4* and *skn-1* blunted the transcriptional induction of *apd-3* by metformin (Fig. 4b). *pha-4*, but not *skn-1* RNAi, blunts the protein expression of APD-3 in response to metformin (Fig. 4c-f). While *pha-4* RNAi eliminated the transcriptional induction of *apd-3* and *hps-5* by metformin (Extended Data Fig. 4a), *pha-4* overexpression resulted in significant increased mRNA expression of *apd-3* and *hps-5* (Fig. 4g). This suggests that among all transcription factors tested, PHA-4 is the only one consistently regulating *apd-3* expression.

**Fig. 4.**
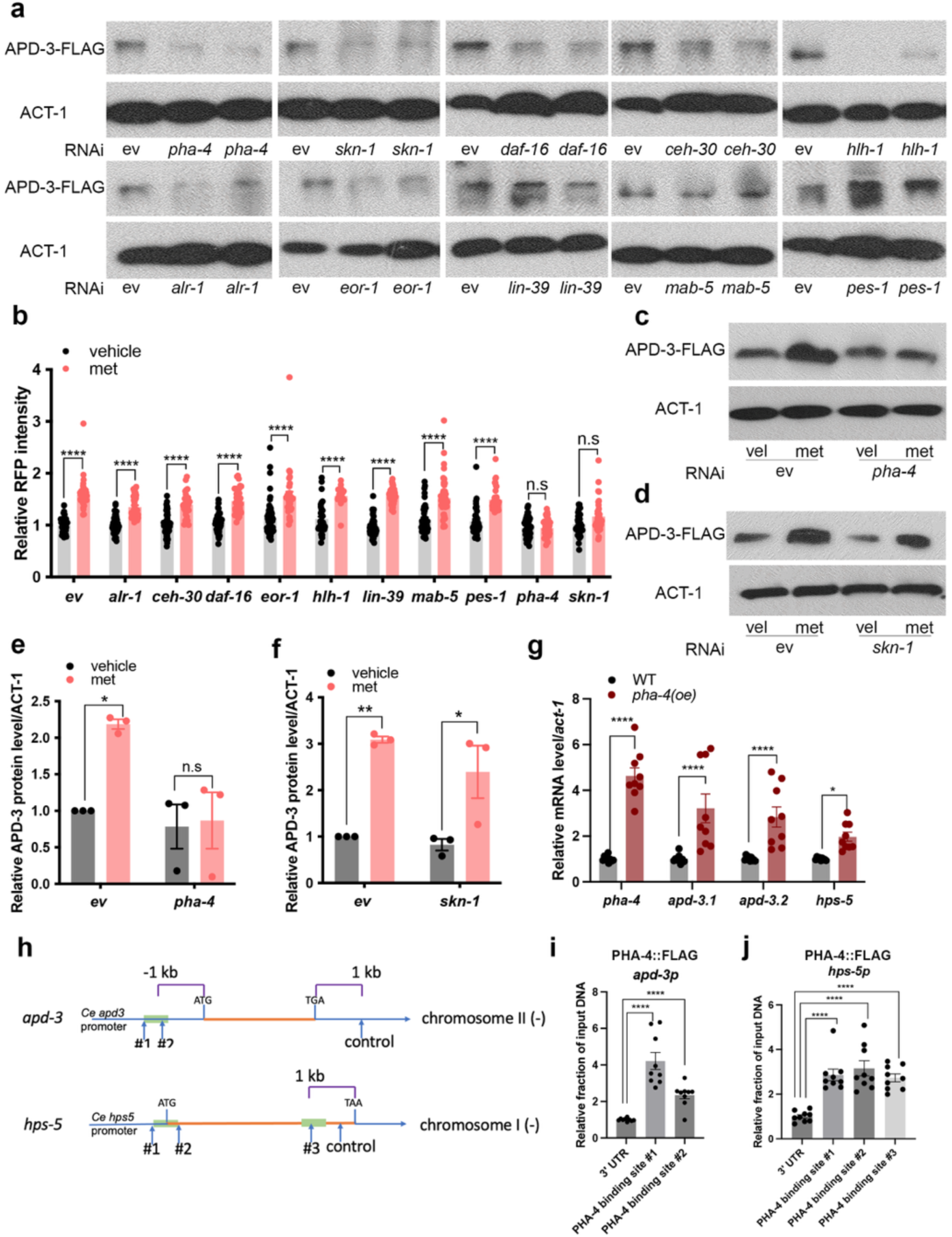
| The transcription factor PHA-4/FOXA is required for metformin-induced *Ce apd-3* expression and longevity in *C. elegans*. **a**, APD-3 protein expression in *pha-4*, *skn-1*, *daf-16*, *ceh-30*, *hlh-1*, *alr-1*, *eor-1*, *lin-39*, *mab-5*, *pes-1* RNAi compared to empty vector RNAi. **b**, RNAi to *pha-4* and *skn-1* eliminates metformin-induced *Ce apd-3* reporter expression (two-way ANOVA). **c-f**, RNAi targeting *pha-4* but not *skn-1* eliminates metformin-induced APD-3 protein expression (two-way ANOVA). **g**, *pha-4*, *apd-3* and *hps-5* mRNA expression is increased in *pha-4* overexpression strain (two-way ANOVA). h, Primer design for ChIP assay: green boxes indicate the predicted PHA-4 binding site, orange lines indicate the open reading frame, blue arrows indicate the primers detecting sites. Two *apd-3* promoter fragments and three *hps-5* promoter fragments were monitored, with primers at 3’UTR serving as negative controls. i,j, The expression of two *apd-3* promoter fragments was elevated compared to the *apd-3* 3’UTR, and the expression of three *hps-5* promoter fragments was elevated compared to the *hps-5* 3’UTR in the PHA-4::FLAG strain (two-way ANOVA). Results are representative of 3 biological replicates. All bars indicate means and SD. *p < 0.05, **p < 0.01, ***p < 0.001, ****p < 0.0001.

We next performed chromatin immunoprecipitation (ChIP) to verify the direct binding of PHA-4 protein to the promoter regions of LRO genes. There is significant enrichment of the 5’ upstream promoter region but not the 3’ untranslated region of *apd-3* and *hps-5* genes using PHA-4::FLAG as probe (Fig. 4h-j, Extended Data Fig. 4b,c), confirming the direct binding and regulation of PHA-4 on LRO genes.

### Biguanides extend lifespan by increasing PHA-4/FOXA expression and activity

We identified that *pha-4* directly binds to the promoter regions of LRO genes to regulate their expression. Next, we investigated the function of *pha-4* in the lifespan-promoting pathway of biguanides. Loss-of-function of *pha-4*, either through genetic mutants or RNAi, demonstrated resistance to metformin- and phenformin-induced lifespan extension (Fig. 5a,b; Extended Data Fig. 5a,b). Polysome profiling indicated that phenformin increased both total *pha-4* RNA expression and its polysome-associated RNA (Fig. 5c), suggesting that phenformin enhances both the transcription and translation of *pha-4*. This was further confirmed by the observation that both metformin and phenformin increased *pha-4* mRNA and protein expression (Fig. 5d,e; Extended Data Fig. 5c,d).

**Fig. 5.**
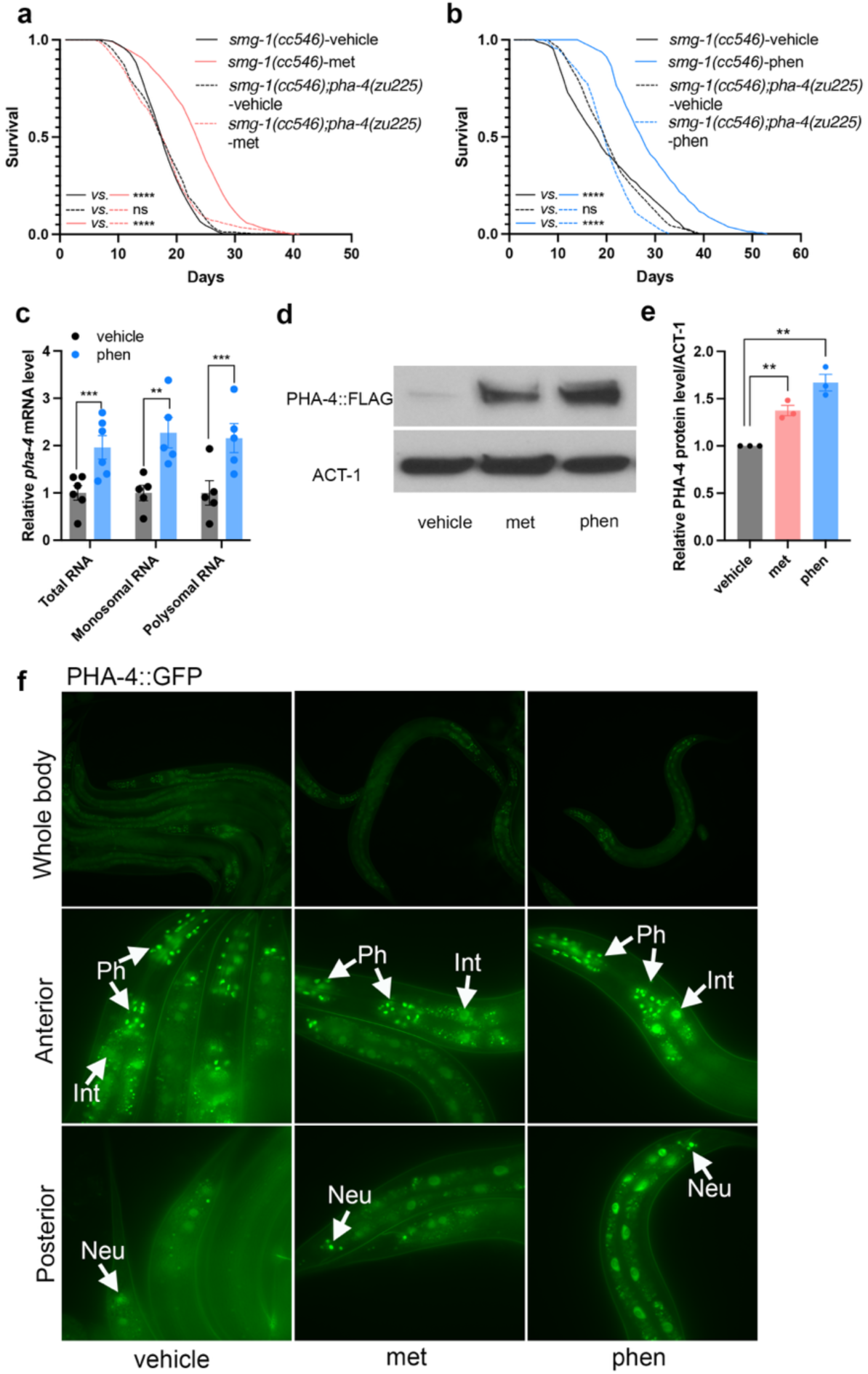
**| Biguanides extend life span by increasing PHA-4 expression and activity a,b**, Metformin and phenformin extend lifespan in *smg-1(cc546)* animals, but not in *smg-1(cc546);pha-4(zu225)* animals (log-rank test). **c**, Total RNA, monosomal and polysomal RNA levels of *pha-4* increased with phenformin treatment (two-way ANOVA). **d,e**, Metformin and phenformin increase PHA-4 protein expression (Student’s t-test). **f**, Fluorescence images of PHA-4::GFP localization in vehicle, metformin and phenformin treatments. Results are representative of 3-5 biological replicates. All bars indicate means and SD. *p < 0.05, **p < 0.01, ***p < 0.001, ****p < 0.0001.

Notably, *pha-4* has three isoforms, and biguanides predominantly increased the expression of isoform a (Extended Data Fig. 5c,d), which corresponds to the ∼110 kDa protein detected.

Additionally, high-resolution fluorescence microscopy revealed that *pha-4* protein is ubiquitously located throughout the body. Upon metformin and phenformin treatment, there was an increase in nuclear localization of PHA-4::GFP in the pharynx, intestine, and neurons, particularly in the tail neurons (Fig. 5f). This suggests that biguanides promote *pha-4* expression and facilitate nuclear entry of the PHA-4 protein in specific tissues, where it may induce LRO gene transcription and consequently extend lifespan.

### PHA-4 promotes lifespan extension via the LRO

Since metformin extends lifespan by increasing *pha-4* expression and activity, we next explored whether genetic overexpression of *pha-4* could provide similar benefits. We found that *pha-4* overexpression extended lifespan compared to wild-type animalss (Fig. 6a-c; Extended Data Fig. 6a,b), consistent with previous findings^73–75^. Moreover, *pha-4* overexpression led to hypersensitivity to metformin treatment, doubling metformin’s lifespan-promoting effect (Fig. 6a). This is the first instance of a genetic manipulation that intensifies the health benefits of biguanides.

**Fig. 6.**
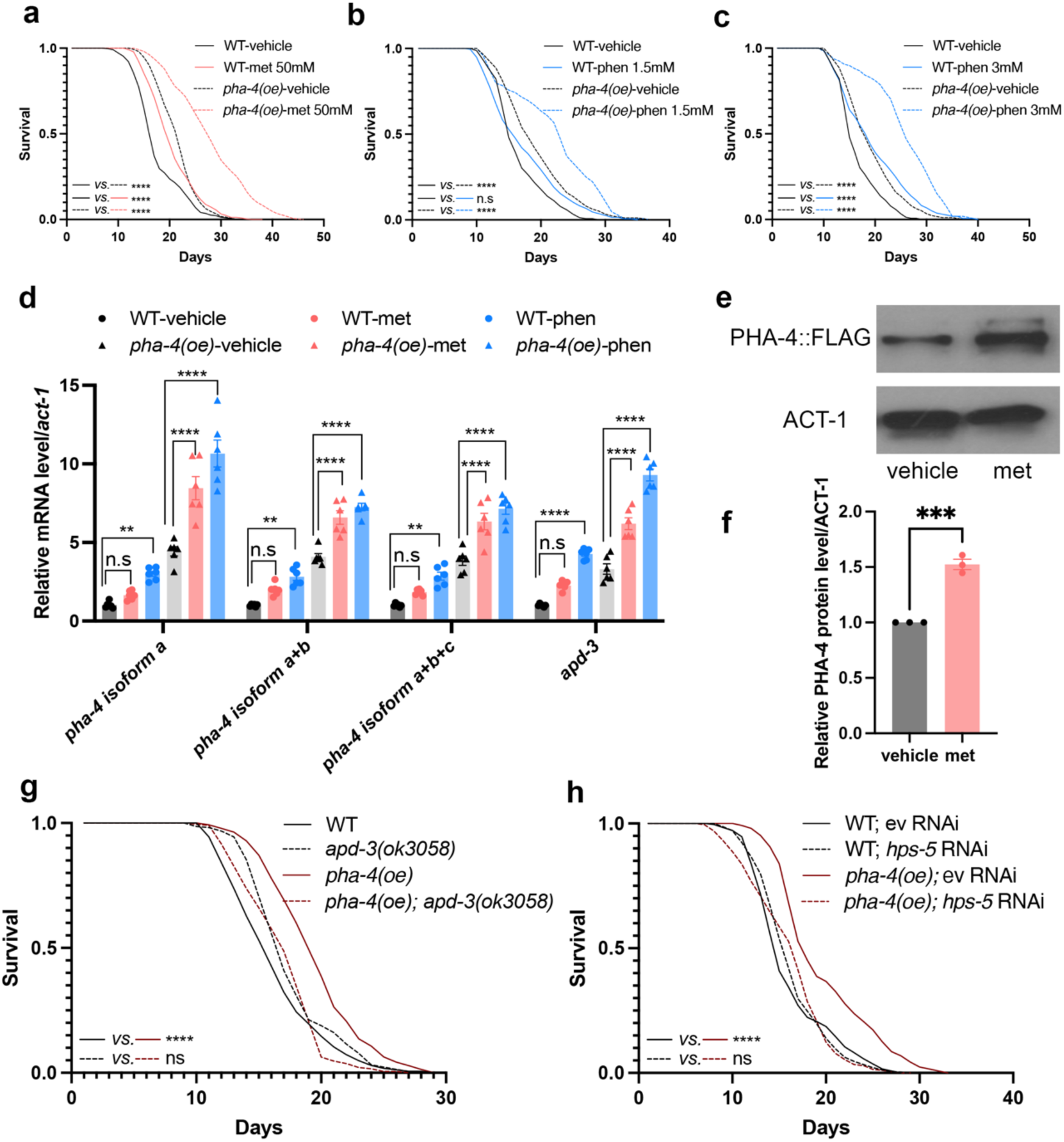
| Increased PHA-4 expression mimics the beneficial effects of biguanides and leads to hypersensitivity to biguanide treatment. **a**, Metformin at 50 mM increased lifespan in both wild-type and *pha-4* overexpression animals (log-rank test). **b,c**, Phenformin at 1.5mM increased lifespan in *pha-4* overexpression animals but not in wild-type animals, while phenformin at 3 mM increased lifespan in both wild-type and *pha-4* overexpression animals (log-rank test). **d**, Metformin at 50 mM and phenformin at 3mM further increase *pha-4* and *apd-3* mRNA expression in *pha-4* overexpression animals (two-way ANOVA). **e,f**, Metformin at 50 mM increased PHA-4 protein expression in *pha-4* overexpression animals (Student’s t-test). **g,h**, *apd-3(ok3058)* mutants and *hps-5* RNAi eliminated *pha-4* overexpression-induced lifespan extension effect in *C. elegans* (log-rank test). Results are representative of 2-3 biological replicates. All bars indicate means and SD. *p < 0.05, **p < 0.01, ***p < 0.001, ****p < 0.0001.

Additionally, using different doses of phenformin, we noticed that *pha-4* overexpression animals were oversensitive to low doses of phenformin (Fig. 6b,c). Phenformin at 1.5 mM did not extend lifespan in wild-type animals but significantly increased lifespan in *pha-4* overexpression animals (2.9 days of lifespan extension). Meanwhile, phenformin and 3 mM, which minimally extended lifespan in wild-type animals, doubled the effect in *pha-4* overexpression animals (3.1 days extension in wild-type *vs.* 6.5 days extension in *pha-4* overexpression animals). This hypersensitivity is likely due to further induction of *pha-4* mRNA and protein expression with metformin (50mM) and phenformin (3mM) in *pha-4* overexpression animals. (Fig. 6d-f).

We also observed the further induction of *apd-3* mRNA expression with metformin or phenformin treatment in *pha-4* overexpression animals (Fig. 6d). In addition, the loss of function of an LRO gene (*apd-3* mutant and *hps-5* RNAi) abolished the lifespan extension induced by *pha-4* overexpression (Fig. 6g,h), indicating that LRO genes are necessary downstream effectors of *pha-4* in the aging process.

### PHA-4/FOXA is required for lifespan extension induced by mitochondrial complex I inhibition, and AMP-kinase activation

It has been previously reported that *pha-4* is necessary for lifespan extension induced by dietary restriction and CeTORC1 inhibition but not the insulin-like signaling pathway^73–75^. We confirmed that *pha-4* and LRO genes are elevated with dietary restriction and CeTORC1 inhibition, and both *pha-4* and LRO genes (including *apd-3* and *hps-5*) are required in dietary restriction and CeTORC1 inhibition-induced lifespan (Extended Data Fig. 7a-g). Interestingly, like *pha-4*, LRO genes are not required in the insulin-like signaling pathway (Extended Data Fig. 7h).

Furthermore, like *pha-4* overexpression, which increases sensitivity to biguanide treatment, CeTORC1 inhibition combined with *pha-4* overexpression leads to a dramatic further extension of lifespan (Extended Data Fig. 7i).

We previously demonstrated that mitochondrial complex I, AMP-kinase, and LRO genes function within the same pathway to mediate the response to metformin. Next, we explored whether *pha-4* lies in the same genetic pathway. We found that *pha-4* loss-of-function abolished the lifespan extension effect induced by mitochondrial complex I deficiency through *nuo-6* RNAi (Fig. 7a). Additionally, *nuo-6* RNAi increased native PHA-4 protein expression (Fig. 7b,c). *pha-4* was also necessary for lifespan extension induced by *aak-2* overexpression (Fig. 7d).

**Fig. 7.**
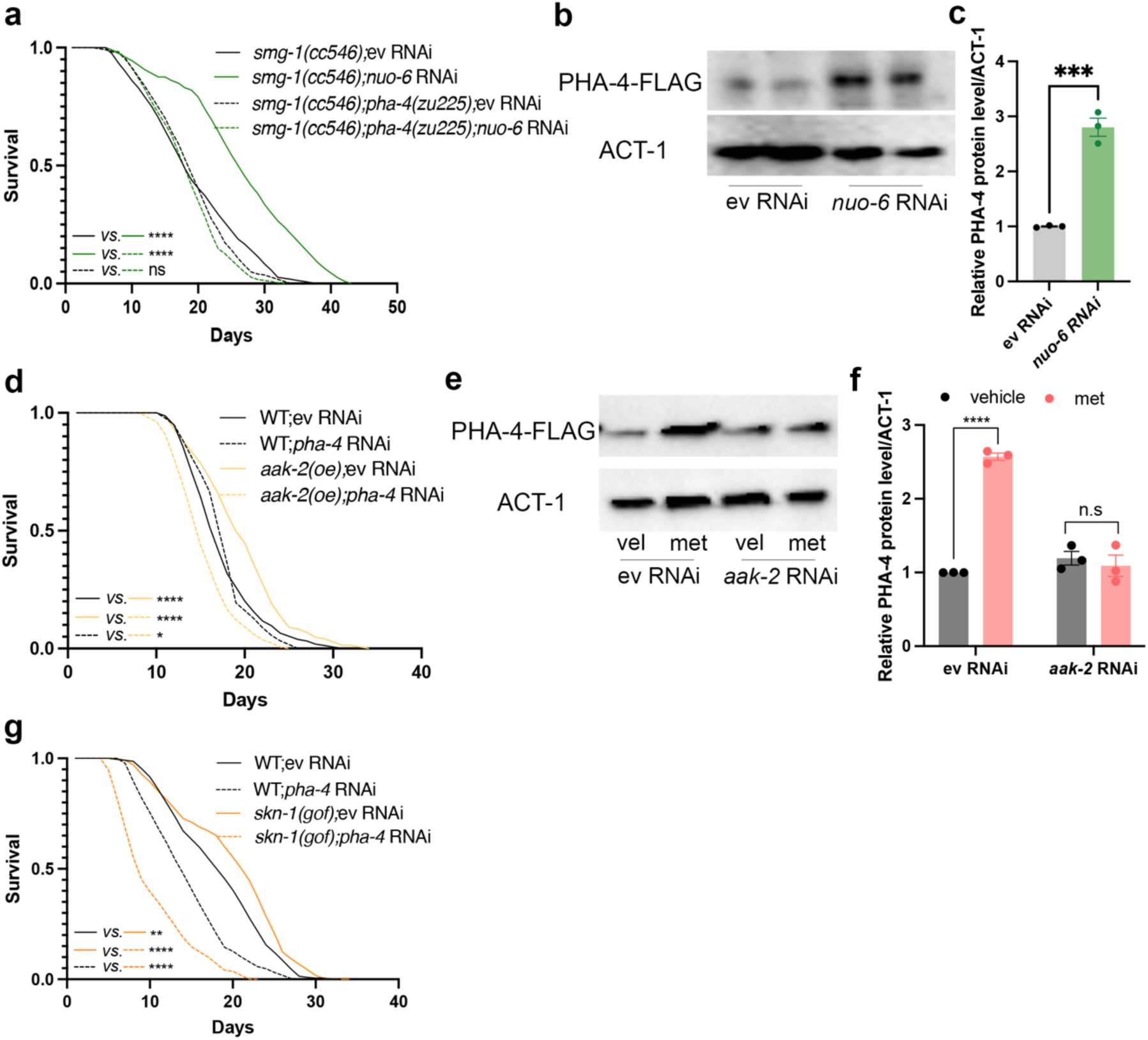
| PHA-4/FOXA is required for lifespan extension induced by mitochondrial complex I inhibition, AMP-kinase activation, and *skn-1* activation. **a**, *nuo-6* RNAi extends lifespan in *smg-1(cc546)* but not *smg-1(cc546);pha-4(zu225)* animals (log-rank test). **b,c**, *nuo-6* RNAi increase native PHA-4 protein expression (Student’s t-test). **d**, *aak-2* overexpression extends lifespan in animals fed empty vector RNAi, but not in animals fed *pha-4* RNAi (log-rank test). **e,f**, Metformin induced native PHA-4 protein expression in animals fed empty vector RNAi, but not in animals fed *aak-2* RNAi animals (two-way ANOVA). **g**, The *skn-1 (lax188)* gain-of-function mutation extends lifespan in animals fed an empty vector RNAi, but not in those fed *pha-4* RNAi (log-rank test). Results are representative of 3-4 biological replicates. All bars indicate means and SD. *p < 0.05, **p < 0.01, ***p < 0.001, ****p < 0.0001.

However, *aak-2* loss-of-function by RNAi did not abolish the lifespan extension effect induced by *pha-4* overexpression (Extended Data Fig. 7j). Furthermore, in the absence of *aak-2*, metformin failed to increase PHA-4 protein expression (Fig. 7e,f). These results demonstrate that PHA-4/FOXA is required for lifespan extension induced by mitochondrial complex I inhibition and AMP-kinase activation, but not the other way around.

Additionally, *pha-4* RNAi abolishes *skn-1* gain-of-function induced lifespan extension (Fig. 7g), while *skn-1* RNAi did not block the lifespan extension effect induced by *pha-4* overexpression (Extended Data Fig. 7k), suggesting *pha-4* is required in *skn-1*’s lifespan benefits, another known metformin effector^25,52^. Demonstrating that *pha-4* is a central regulator required for lifespan extension across multiple longevity pathways in *C. elegans*.

## DISCUSSION

Biguanides, such as metformin and phenformin, engage multiple cellular pathways, yet the mechanisms through which these compounds promote longevity remain incompletely understood. Here, an unbiased screen of 1,046 metabolic genes, identifies lysosome related organelle (LRO) biogenesis as a previously unrecognized requirement for biguanide-induced lifespan extension in *C. elegans*. Our findings position LRO-associated gene expression as a downstream effector of multiple longevity-promoting interventions, including inhibition of mitochondrial complex I and CeTORC1. We further identify the FOXA-family transcription factor PHA-4 as a direct regulator of LRO genes in response to biguanides and show that neuronal expression of responsive LRO-associated genes is sufficient to extend lifespan. Together, these findings reveal a transcriptional connection between metabolic stress, organelle homeostasis, and organismal longevity, and suggest that the endolysosomal system may help translate the effect of metabolic interventions into organism-wide benefits

### LRO biogenesis links metabolic stress to longevity

Lysosomes are central to cellular degradation and recycling, in contrast to LROs which are specialized lysosome-related compartments that combine degradative functions and tissue-specialized roles in storage, secretion, membrane trafficking, and signaling^76^. Through these actions LROs contribute to proteostasis and metabolic homeostasis by controlling turnover and recycling of proteins, lipids, and damaged cellular components^77^. These functions become increasingly important during aging, when defects in lysosomal biogenesis and acidification can compromise cellular maintenance and promote the accumulation of damaged material that drives dysfunction^76^. Consistent with this idea, *C. elegans* mutants like *daf-2* and *isp-1* that display increase longevity, lysosomal function is maintained at a significantly higher level that age-matched controls^76^. Lysosomes can also act as signaling hubs through LIPL-4/LBP-8 to activate nuclear hormone receptors to promote lifespan extension in *C. elegans*^77^

Our findings extend these observations by identifying LRO-associated genes as determinants of biguanide-induced longevity. Rather than implicating lysosomal degradation alone, our screen highlights the machinery associated with specialized lysosome-related compartments as a component of the response to metabolic interventions. The requirement for LRO-associated genes in lifespan extension by both ceTORC1 and mitochondrial complex I inhibition further suggests that LRO function could represent a shared downstream effector of distinct longevity promoting pathways. This convergence is important because it raises the possibility that organelle maintenance and signaling constitute a common cellular response to otherwise distinct metabolic perturbations.

Biguanide treatment also increased LRO gene expression that is consistent with transcriptional remodeling of the endolysosomal system as a part of the longevity response. However, increased expression of the LRO-associated genes does not, in isolation, establish changes in organelle abundance, identity, and/or activity. Determining whether biguanides alter LRO biogenesis, cargo trafficking, degradation or signing is critical to define the functional consequences of this transcriptional response. Nevertheless, the genetic requirement for LRO-associated genes establishes a functional connection between these specialized compartments and longevity warrants further investigation.

### Neuronal LRO-responsive gene expression promotes longevity

An unexpected finding is that neuronal expression of LRO-associated genes is sufficient to extend lifespan. Although LROs are often associated with specialized cellular functions (e.g., storage activities of gut granules^78^), the underlying endolysosomal trafficking machinery is not restricted to a single tissue^55^. Neurons, in particular, depend on efficient lysosomal degradation, autophagy, and membrane trafficking in order to maintain proper maintenance of cellular function^79^. Our results therefore raise the possibility that neuronal deployment of LRO-associated molecular machinery can influence aging beyond its effects within the expressing cells.

One explanation is that neuronal LRO-associated gene expression alters neuroendocrine communication and thereby coordinates protective responses across tissues. Neuronal signaling is already recognized as a means of coupling cellular metabolic state to organismal longevity^80^. For example, overexpression of the neuropeptide NLP-11 can extend lifespan downstream of lysosomal lipid metabolism^81^, which illustrates how changes in neuronal activity may translate intracellular metabolic signals into systemic effects. LRO-associates gene expression could influence neuropeptide processing and/or release, neurotransmission, and other forms of inter-tissue communication^81^. Alternatively, these genes may perform neuronal functions that do not require the formation of a canonical LRO, but may promote neuronal stress resistance in ways that are additionally beneficial to the organism such as XBP-1s expression in neurons that elicits organism-wide proteostasis responses^82^. These possibilities remain to be distinguished experimentally. Demonstrating that neuronal LRO-associated gene expression is sufficient to extend lifespan does not establish that endogenous neuronal LRO biogenesis is necessary for biguanide-induced longevity or that these genes act exclusively via canonical LROs. Nonetheless, our findings identify neurons as a potential site through which LRO-associated pathways can influence organismal aging and further suggest that the consequences of organelle remodeling may extend beyond cell-autonomous maintenance.

### PHA-4 connects biguanide exposure to LRO gene expression

How do biguanides engage the programmed LRO-associated transcriptional response? Our findings identify the *C. elegans* FOXA-family transcription factor, PHA-4, as a candidate regulator that links biguanide exposure to LRO gene expression. Because PHA-4 has been characterized for is critical roles in dietary restriction, specifically metabolic adaptation, stress resistance and longevity^70,83^ and its established roles in autophagy and cellular maintenance^70^, it lies at the intersection of nutrient sensing and homeostasis. Our chromatin precipitation experiments demonstrate that PHA-4 binding to LRO gene promoters, supports the direct role in transcriptional control and the biguanide-induced increase in *pha-4* expression and translation provide a potential mechanism for enhancing this regulatory program. Moreover, *pha-4* overexpression promotes longevity and further increases the lifespan benefit associated with biguanide (met?) treatment further demonstrating the dynamic range of this malleable affecter.

These results extend the established role of PHA-4 beyond classical dietary restriction and stress response programs by implicating LRO-associated genes as additional targets through which this transcription factor can influence longevity. The observation that PHA-4 overexpression enhanced metformin-associated lifespan extension is consistent with the possibility that increased transcriptional capacity can strengthen a limiting component of the longevity response. PHA-4 could therefore provide a regulatory link between metabolic perturbation and the cellular machinery that is required to sustain homeostasis across the lifespan. However, whether this enhancement reflects increased LRO activity specifically, or additional PHA-4-responsive processes remains to be established.

### Integrating LROs with mitochondrial, nuclear pore, and ether lipid pathways

The identification of LRO-associated genes provides an opportunity to integrate several emerging mechanisms underlying the positive health benefits of biguanide action. Previous work has implicated mitochondrial complex I, the nuclear pore complex (NPC), CeTORC1, and ether lipid metabolism in the response to metformin and phenformin^49^ ^52^. Our findings add LRO-associated gene expression to this network and indicate that LRO-related machinery is required for lifespan extension following inhibition of both mitochondrial complex I and CeTORC1. This convergence suggests that LROs may participate in a shared response to metabolic perturbation rather than functioning exclusively downstream of a single drug target.

The NPC and ether lipid metabolism offer potentially relevant connections to this response. Biguanides have been reported to alter NPC function, with changes in nuclear transport and mitochondrial respiration contributing to mTORC1 inhibition and longevity-associated stress responses^49^. Biguanide treatment also increases ether lipid levels, and disruption of ether lipid-processing enzymes attenuates lifespan extension^52^. Because membrane composition and lipid trafficking influence endomembrane organization and function, ether lipid remodeling could plausibly intersect with LRO biogenesis or activity. In this model, changes in cellular metabolism and nuclear transport would be accompanied by lipid remodeling and altered expression of LRO-associated genes, collectively supporting adaptive cellular maintenance.

The proposed relationship among the NPC, ether lipids, and LROs is an intriguing hypothesis rather than an established linear pathway. Our results do not yet demonstrate that NPC-dependent changes drive ether lipid remodeling or that ether lipids directly regulate LRO biogenesis during biguanide treatment. Testing these relationships through genetic epistasis, lipidomic profiling, and direct measurements of LRO structure and function will be important to establish the order and directionality of these events. If these pathways converge functionally, they may define a broader nucleus–membrane–lysosome axis through which metabolic interventions coordinate cellular adaptation and organismal longevity.

### Implications for understanding biguanide mediated health across the lifespan

Metformin is widely prescribed for type 2 diabetes, and its clinical applications extend to other metabolic conditions, including gestational diabetes and polycystic ovary syndrome^84^.

Beyond its metabolic effects, metformin has been investigated for potential actions on aging-associated processes, including mitochondrial metabolism, insulin signaling, inflammation, and autophagy^85,86^. Studies have also associated metformin use with changes in cholinergic function^87^ and with outcomes relevant to cognitive decline and dementia^88^ ^89,90^. These diverse effects underscore the complexity of biguanide biology and the need to identify the cellular processes that connect metabolic perturbation to physiological outcomes.

Our findings identify LRO-associated gene expression as one such process in *C. elegans*. By linking biguanide exposure to PHA-4-dependent transcription and establishing a requirement for LRO-associated genes in lifespan extension, this work provides a framework for investigating how endolysosomal remodeling contributes to longevity. The sufficiency of neuronal expression further suggests that this machinery may participate in communication between tissues, although the relevant signals and their conservation remain unknown.

Ultimately, identifying LRO-associated pathways as effectors of biguanide-induced longevity opens new directions for studying the relationship between organelle biology and aging. If conserved, these pathways could help explain how metabolic interventions engage cellular maintenance programs and could provide candidate markers for understanding variation in drug responsiveness. More broadly, this work positions LRO-associated gene regulation as a promising connection between nutrient and metabolic sensing, intracellular homeostasis, and organismal longevity.

## SUPPLEMENTAL TABLES

**Table S1**. Tabular results and biological replicates for longevity assays

**Table S2**. Strains

## METHODS

### Nematode Strains

All nematode strains were grown at 20°C, and maintained following standard procedures (Brenner, 1974). N2 Bristol was used as the wild-type strain. Strains used in this paper were listed in Supplementary Table 2.

### Human neuron Cell Lines and Culture Conditions

Human neuron precursor cells (NPC 8831 and NPC 01-179) were cultured in Neural Expansion Medium (a combination of Neurobasal® Medium 49% (Thermo), Advanced™ DMEM⁄F-12 49% (Thermo), Neural Induction Supplement 2% (Thermo)) for induction. After 21 days, differentiated neuron cells were treated with vehicle or metformin for 24h before harvested for further testing.

### Chemicals and Antibodies

Metformin and phenformin (Sigma) were dissolved in water with the stock solutions as 1 M and 0.2 M respectively. For western blotting, primary antibodies used including anti-FLAG m2 (Sigma), anti-AP3D1 (Novus), FOXA1 (Cell Signaling), FOXA2 (Cell Signaling), p-AMPK alpha T172 (Cell Signaling), AMPK alpha (Cell Signaling), Actin (Abcam).

### Microinjection and CRISPR/Cas9 Gene Editing

CRISPR-mediated gene editing was performed according to protocol (https://doi.org/10.1534/genetics.115.179382). Briefly, to create APD-3::3X FLAG strain, single-stranded oligonucleotides homology repair template: 5’-CTAATTCAATCGATAATTCAAGACGTTTCGGAGATTTGCGCTCGAGCCGACTACAAAGACCATGACGGTGATTATAAAGATCATGACATCGATTACAAGGATGACGATGACAAGTAGAAATGCTCATAATCACCCCAATTGCTGCTCTTTTTTTTTTGTGCTCATC –3’ and crRNA 5’-GGGUGAUUAUGAGCAUUUUC –3’ were synthesized from Integrated DNA Technologies. CRISPR injection mix reagents were added in the following order: tracrRNA (4µg/µl): 5µl; dpy-10 crRNA (8µg/µl): 0.4µl; *dpy-10* ssODN (500ng/µl): 0.55µl; *apd-3* crRNA (8µg/µl): 1µl; *apd-3*::3x Flag repair template (1µg/µl): 2.2µ; KCl (1M): 0.5µl; Hepes pH7.4 (200mM): 0.75µl; H2O: add if necessary to reach a final volume of 20µl; Cas9 prep (10µg/µl): 5µl was added at the end, mixed by pipetting, spun for 2 min at 13000 rpm and incubated at 37 °C for 10 min. Mixes were microinjected into the germline of day 1 adult hermaphrodite worms using standard methods (https://doi.org/10.1895/wormbook.1). Alleles were verified by PCR and strains and most strains were backcrossed to N2 wild type worms 4 times before use to eliminate off-target mutations.

### Generation of transgenes

For the Ce *apd-3* promoter reporter (Fig. 1e), 5kb of *apd-3* promoter region were amplified with following cloning primers: forward: 5’-GCCACTCCAAAGCTTGCATGGACGCCCATGTTGTTTTCG -3’, reverse 5’-GTCCTTTGGCCAATCCCGGGAGAGCAACGACATTGCTGACG -3’, PCR products were then assembled with fire vector pPD95.75 digested at the BamH1 and Spn1 sites using Gibson Assembly protocol (https://doi.org/10.1038/nmeth.1318). Plasmid were injected at 20 ng/µl into the gonad of wild type adult animals with co-injection marker *myo-2p::NLS::GFP* at 2.5 ng/µl. The *Ce apd-3* promoter reporter was integrated into the genome with 250 J m−2 UV-C using a Stratalinker 2400 UV crosslinker (Stratagene, La Jolla, CA, USA) and screened for the successfully integrated lines.

To generate transgenic animals expressing *apd-3* in neurons, 3756 bp of *apd-3* cDNA was PCR amplified using following primers: forward: 5’-GCTAGCTCGAAGAAATGGCGTTACGCAAGGTGCGT –3’, reverse 5’-GGTACCTGAGCATTTTCAGGCTCGAGCGCAAATCTC-3’, and cloned into a plasmid where gpd-2 SL2 sequence with GFP ORF was added between *apd-3* stop codon and *unc-54* 3’UTR. *sur-5* and *raga-1* promoter were subsequently PCR amplified and inserted.

### Feeding RNAi in *C. elegans*

The RNAi clones used in this study were all isolated from a genome-wide *E. coli* feeding RNAi library and fed to *C. elegans* as described previously (Pino et al., 2013). Synchronous *C. elegans* were obtained by bleach treatment of gravid adults, and after 54 hours of RNAi feeding, animals were harvested and examined as L4/young adults unless noted otherwise.

### Quantitative RT-PCR

To quantify changes in mRNA abundance in nematode, total RNA was extracted using RNAzol (Invitrogen) according to manufacturer instructions. RNA was treated with RNAse free DNAse prior to reverse transcription with the Quantitect reverse transcription kit (Qiagen). Quantitative PCR was conducted in triplicate using Quantitect SYBR Green PCR reagent (Qiagen) following manufacturer instructions on a Bio-Rad CFX96 Real-Time PCR system (Bio-Rad). For *C. elegans*, all assays were performed with 2000 animals at late L4 stage per sample. Drug treatments were started from synchronous L1 larvae stage and ended as late-L4 stage. Drug treated worms were harvested by washing off of plates and washed an additional 4 times with M9 buffer, allowing worms to settle by gravity between washes. Worms were then flash frozen in liquid nitrogen and kept in −80 °C until RNA preparation. See sequences of used primer sets in Supplementary Table 2. Expression levels of tested genes were presented as normalized fold changes to the mRNA abundance of *act-1* for worms by the ΔΔCt method.

### Western Blotting

For *C. elegans*, young adult worms were isolated by washing with M9 buffer and centrifuged into a pellet before overnight storage at -80°C. Worm lysates were prepared by adding RIPA buffer and proteinase inhibitor cocktail (Roche) to thawed lysates, followed by water bath sonication in Diagenode Biorupter XL 4 at maximum strength for 15 minutes. Lysates were cleared by centrifugation at 21,000 *g* for 15 minutes at 4°C and supernatant was collected. For human neuron cells, cell lysates were prepared immediately following the indicated treatments by boiling in 0.5% SDS for 10 minutes. Protein concentrations were measured using Pierce BCA Assay (Thermo Fisher). Lysates were subsequently mixed with 4X Laemmli buffer (Bio-Rad) and boiled for 10 minutes before samples were run on SDS-PAGE protocol (Bio-Rad) and transferred to nitrocellulose membrane via wet transfer at 100V for 1 hour. Immunoblotting was performed according to the primary antibody manufacturer’s protocol. Secondary antibody treatment utilized goat-anti-rabbit HRP conjugate or goat-anti-mouse HRP conjugate (GE Healthcare) at 1:5,000 dilution. HRP chemiluminescence was detected via West-Pico substrate (Thermo Pierce). The western blot results shown are representatives of at least two independent biological replicates.

### Imaging and Fluorescence Intensity Analysis

CeAPD-3 Promoter Reporter Animals were treated with drugs or RNAi for indicated times, paralyzed with 1 mg/ml of levamisole, and then imaged in 96-well format with a Leica DM6000 microscope outfitted with a mCherry filter set and MMAF software. Endogenous PHA-4::GFP::3xFLAG animals were imaged with Leica Thunder microscope outfitted with a GFP filter. Image analysis was conducted with MATLAB (MathWorks, Inc.) as described previously (Pino et al., 2013). All RFP intensity tests were carried out in biological triplicate or quadruplicate with at least 30 animals tested per replicate.

### PHA-4 Chromatin Immunoprecipitation (ChIP)

Synchronous L4 animals (∼6000 per plate × 8 large plates) were generated from three independent egg preps of PHA-4::GFP::3xFLAG transgenic animals. Animals were washed in M9 with 0.005% triton X-100 three times, washed once with M9 with 0.005% triton with 1% formaldehyde, then frozen drop wise in 3 pellet volumes of the same cross-linking buffer (M9 plus 0.005% triton X-100 plus 1% formaldehyde) in liquid nitrogen and kept at −80C. Pea-size frozen pellets were crushed in a dry-ice-chilled mortar and pestle, and ground into powder until worm carcasses are disturbed. After thawing, animals were formaldehyde crosslinked at room temperature for 20 minutes, followed by quenching with 125 mM glycine (final concentration) at room temperature for 5 minutes. Pellets were washed three times in ice cold PBS, spinning each time 2 minutes 4400 rpm between washes at 4C. Pellets were then resuspended in 2 pellet volumes ice cold FA lysis buffer (50 mM HEPES: adjust pH to 7.5 with KOH, 150 mM NaCl, 1 mM EDTA, 0.1% sodium deoxycholate, 0.2% Sodium Lauryl Sarcosine (AKA Sarkosyl; sodium lauryl sarcosinate), and 2mM PMSF added immediately before use. Sonication was conducted in a Qsonica Q800R with total sample volume not exceeding 180ul per tube with total sonication time of 25 minutes, amplitude 70%, 30 second pulses on alternating with 30 seconds off. The resulting chromatin was cleared by centrifugation at 14,000rpm (21,000 g) for 15min at 4C. The supernatant was retained and protein quantified. One mg of chromatin was used for chromatin immunoprecipitation diluted to 1 mL final volume with no detergent FA Lysis buffer (50 mM HEPES: adjust pH to 7.5 with KOH, 150 mM NaCl, 1 mM EDTA, and 2 mM PMSF added immediately before use). Triton X-100 was added from 25% stock to 1% final concentration.

Each 1 mL chromatin was pre-cleared with 30 µl of magnetic protein G Sepharose at 4°C for 1hr. Fifty microliters were removed and used to assess input DNA. Pre-blocked 30uL magnetic protein G-sepharose (with 1mg/ml BSA and 0.3 mg/ml of salmon sperm DNA in FA lysis buffer + 1% Triton X-100) were added per IP (primary antibody and negative control IgG antibody) along with 5 µg of A-11120 mouse anti-GFP monoclonal antibody (Invitrogen) or IgG2a isotype control (02-6200, Invitrogen). Chromatin IPs were incubated overnight at 4°C on a Nutator. Beads were washed five times with 1 ml of no detergent FA lysis buffer + 1% Triton X-100, followed by 1 ml of no detergent FA lysis buffer +1% Triton X100 + 0.5 M NaCl (3 minute wash end over end rotator). Beads were washed with 1 ml TE and immune complexes were eluted with 100 µL ChIP elution buffer 50 mM Tris-Cl, pH 7.5, 10 mM EDTA, 1% SDS 10 minutes at 65C. An equal volume of RNAse A mix (50 mM Tris pH 8.0 99.5 parts to 0.5 part RNAse A sigma R4642 in 50% glycerol (stock 33 mg/mL)) was added to eluted ChIP and input samples and incubated for 1 hour at 37 degrees C. Thereafterer 2 µL per 100uL of 20mg/mL ChIP Proteinase K (4 µL for 200uL of total volume, chromatin plus ChIP elution buffer; PK stock in water +50% glycerol, Sigma P4850) was added to each sample followed by incubation 2 hours at 55C and then 6 hours to overnight at 65C to digest protein and reverse cross links. DNA was cleaned in a Qiagen PCR clean up column and eluted in 50 µL elution buffer. One half µL was added to each qPCR reaction. Signal minus IgG background was expressed relative to the amount of input DNA after calculating the amount of each qPCR reaction from an 8-point standard curve.

Primers used for qPCR of apd-3 and hps-5 genomic loci were recorded in Supplementary Table 2.

### RNA Interference (RNAi)

RNAi clones were isolated from a genome-wide *E. coli* RNAi library, sequence verified and fed to animals. RNAi feeding plates were prepared using a standard NGM recipe with 5 mM isopropyl-B-D-thiogalactopyranoside and 200 mg/ml carbenicillin. RNAi clones were grown for 18 hours in Luria Broth (LB) containing 200 mg/ml carbenicillin with shaking at 37°C. The stationary phase culture was then collected, concentrated through centrifugation, the supernatant was discarded and the pellet was resuspended in LB to 20% of the original culture volume; 250 mL of each RNAi clone concentrate was added to RNAi plates and allowed to dry no more than 48 hours prior to adding the worm embryos or animals.

### Drug Treatment of Plates

Plates were poured and then the next day seeded with the OP50 bacterial food source. Plates were allowed to dry overnight. Metformin and/or phenformin were added to the top of the seeded plates within 12 hours of experimentation. The stock concentration of metformin is 1M while the stock concentration of phenformin is 0.2 M in water. 500 µL of 1 M metformin (or water as vehicle) was added to the plates to make a final concentration of 50 mM. 225µL of phenformin, in addition to 275 µL of water was added to the plates for phenformin treatment final concentration of 4.5 mM (unless otherwise specified in the figure), and 500 µL of water was added to the control plates. Either 6 cm (standard) or 10 cm (for large-scale experiments) were used which have 10 mL or 25 mL total volume of agar-containing media, respectively.

### Longevity Assay

Lifespan analysis was conducted at 20°C as previously published (Zhou, Cell, 2019). Briefly, synchronized L1 animals were seeded onto NGM or RNAi plates seeded with corresponding bacteria (OP50, RNAi) and allowed to grow until the L4 stage. On day 0 as indexed in the figure legend, L4-stage animals were transferred onto NGM or RNAi plates supplemented with 50 mM 5-fluorodeoxyuridine (FUdR) to suppress progeny production. Dead animals were counted every other day. Statistical analysis was performed with online OASIS2 resources (Han, Oncotarget, 2016).

For *smg-1(cc546)* and *smg-1(cc546);pha-4(zu225)* animals, nematodes were grown at the permissive temperature of 24°C for at least two generations prior to beginning experiment. Synchronized L1 animals were maintained at 24°C and allowed to grow until the L4 stage. L4 animals were transferred onto NGM or RNAi plates supplemented with 50 mM FUdR and were moved to the non-permissive temperature of 15°C.

### Polysome Profiling, Density Ultracentrifugation, RNA Preparation

Polysome profiling using *C. elegans* was performed as previously described^91^. For each sample, 30,000 animals of the indicated stage, genotype, strain, or treatment were harvested from 10 cm NGM or RNAi agar plates in M9 and washed three times via gravity settling with fresh M9 to remove bacteria. Worm slurries were then concentrated and solubilized in worm solubilization buffer containing 50 mM Tris-HCl (pH 8.0), 300 mM NaCl, 10 mM MgCl2, 1 mM EGTA, 0.1 mg/ml cycloheximide, 1% Triton X-100, 0.1% sodium deoxycholate,1x cOmplete EDTA-free protease inhibitor, and 125 U/μl SUPERase⋅In RNAse inhibitor. Worms were then homogenized using a motorized pellet pestle with 120 strokes on ice. Homogenates were solubilized at 4°C on a tube rotator for 1 hour and then cleared via centrifugation at 14,000 x g at 4°C for 5 minutes. 100 µL of each lysate were retained as a total RNA control. The remainder of the lysate was then loaded into a 5% (w/v) – 50%(w/v) sucrose gradient prepared in high salt resolving buffer containing 25 mM Tris-HCl (pH 8.0), 0.14 M NaCl, and 10 mM MgCl2 using the Gradient Master (Biocomp Instruments), and centrifuged in a Beckman L8 Ultracentrifuge in a SW41 rotor at 41,000 RPM for 1.5 hours at 4°C, with maximum acceleration and braking. Gradients were then loaded onto an ÄKTA pure purification FPLC connected with an in-line UV fluorescence sensor coupled to a Bio-Rad chromatography fraction collector, and 10 1mL fractions were collected per gradient. Fractions corresponding to the monosome (80S peak) or polysomes (corresponded to all peaks following the monosome) were pooled together, mixed with TriZol LS (Invitrogen), and flash frozen in liquid nitrogen. RNA was extracted from each pooled fraction and the total lysate using the Direct-Zol RNA Miniprep Plut Kit (Zymo Research) and concentrated using the RNA Clean and Concentrator Kit (Zymo Research). rRNA integrity in each fraction was verified using an RNA Tapestation 4000 (Agilent). RNA extracts from the total lysate, monosomal, or polysomal fractions of each sample were then subjected to qRT-PCR analysis.

## QUANTIFICATION AND STATISTICAL ANALYSIS

All the western blotting and dextran diffusion quantifications were conducted in ImageJ. The statistical analyses were performed using Prism (GraphPad Software). All values are presented with mean ± SEM and the number (n) of samples employed is indicated in legends. The statistical differences between control and experimental groups were determined by one-way ANOVA, with p values < 0.05 considered significant. Two-way ANOVA with the Bonferroni corrected for multiple hypothesis testing was performed to determine the significant difference where genetic interferences and drug treatments were applied together. p values < 0.05 were considered statistically significant. The log rank test was used to determine significance in lifespan analyses.

## Data availability

Source data are provided with this paper. Remaining data supporting the findings of this study are available from the corresponding author on reasonable request.

## Acknowledgments

We thank Dr. Read Pukkila-Worley for their creative input. This work was funded by NIH R01AG058256 and R01AG069677 (to A.A.S.), the Weissman Family MGH Research Scholar Award (to A.A.S.), a Glenn Award for Research in Biological Mechanisms of Aging (to A.A.S.), and NIH/NIDDK T32DK007028 (to S.L.), Hevolution Foundation award HF AGE-004 to SPC, T32AG052374 to NLS. Thanks to the NIH/NIDDK-funded NORC of Harvard (P30DK040561) and the NIH/ NIDDK-funded Boston-Area DERC (P30DK135043) for core services. Some strains were provided by the CGC, funded by the NIH Office of Research Infrastructure Programs (P40OD010440), and the *C. elegans* Knockout Consortium.

## Author contributions

Conceptualization, S.L. and A.A.S.; Methodology, S.L. and A.A.S.; Formal Analysis, S.L., N.L.S., F.M.A., A.A.S., and S.P.C.; Investigation, S.L., N.L.S., F.A., Y.Z., A.Y., J.R., K.D., M.J., B.Z., L.W., C.B., J.W., and A.A.S.; Writing – Original Draft, S.L., N.L.S., and A.A.S.; Writing – Review & Editing, S.L., N.L.S., F.M.A., A.A.S., and S.P.C.; Supervision, S.S., R.P., A.A.S. and S.P.C.; Funding Acquisition, A.A.S. and S.P.C.

## Declaration of interests

The authors declare the following financial interests/personal relationships which may be considered as potential competing interests: Alexander A. Soukas has financial interests in Atman Health, LLC, a company developing an AI-based platform for remote clinical care. Dr. Soukas’ interest was reviewed and is managed by MGH and Mass General Brigham in accordance with their conflict-of-interest policies.

**Human Ethics, Animal Ethics, and Consent to Participate declarations**: not applicable.

---

**Extended Data Fig. 1.**
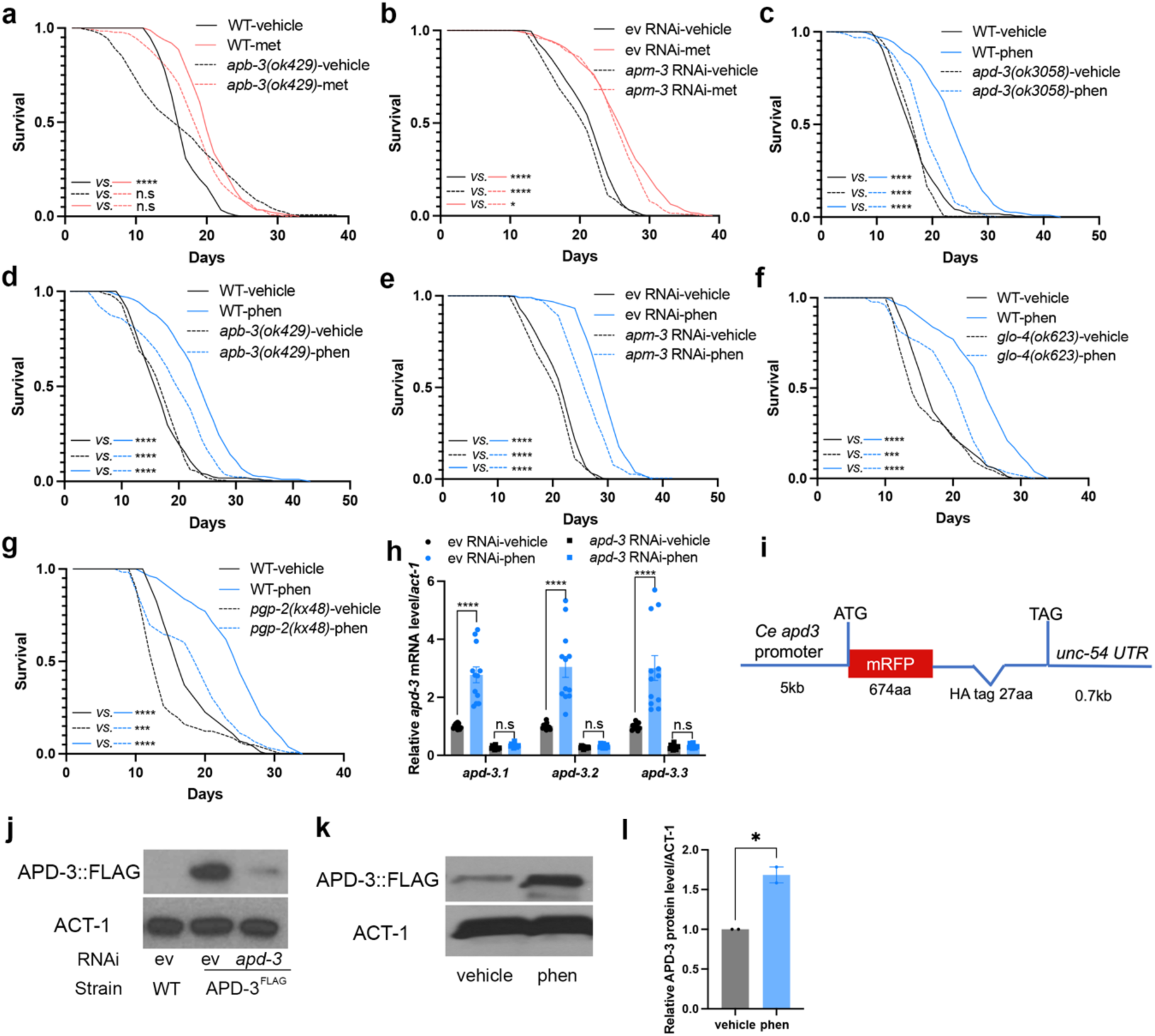
| Biguanides extend lifespan by increasing the expression of genes involved in LRO biogenesis. **a,b** Metformin (50 mM) does not extend the lifespan of *C. elegans* in *apb-3(ok429)* mutants, and metformin’s lifespan extension effect is partially blunted when fed *apm-3* RNAi (log-rank test). **c- g**, The lifespan extension effect of phenformin in *C. elegans* is partially eliminated in *apd- 3(ok3058), apb-3(ok429), glo-4(ok623), pgp-2(kx48)* mutants, or when fed *apm-3* RNAi (log- rank test). **h**, Phenformin increases *apd-3* mRNA expression when feeding empty vector RNAi, but not when feeding *apd-3* RNAi. Additionally, efficient knockout can be achieved using *apd-3* RNAi (two-way ANOVA). **i**, Schematic of the *Ce apd-3p::RFP* promoter reporter. **j**, The creation of the APD-3::FLAG *C. elegans* knock-in strain using CRISPR-Cas9 was confirmed by Western blot, which detected the correct band (∼140KD) of the APD-3 protein using anti-FLAG antibody. Additionally, efficient knockout can be achieved using *apd-3* RNAi. **k,l**, Phenformin treatment (4.5 mM) increases endogenous *C. elegans* APD-3 protein expression (Student’s t-test). Results are representative of 2–4 biological replicates (see also **Table S1** for tabular results and biological replicates). All bars indicate means and SD. *p < 0.05, **p < 0.01, ***p < 0.001, ****p < 0.0001.

**Extended Data Fig. 2.**
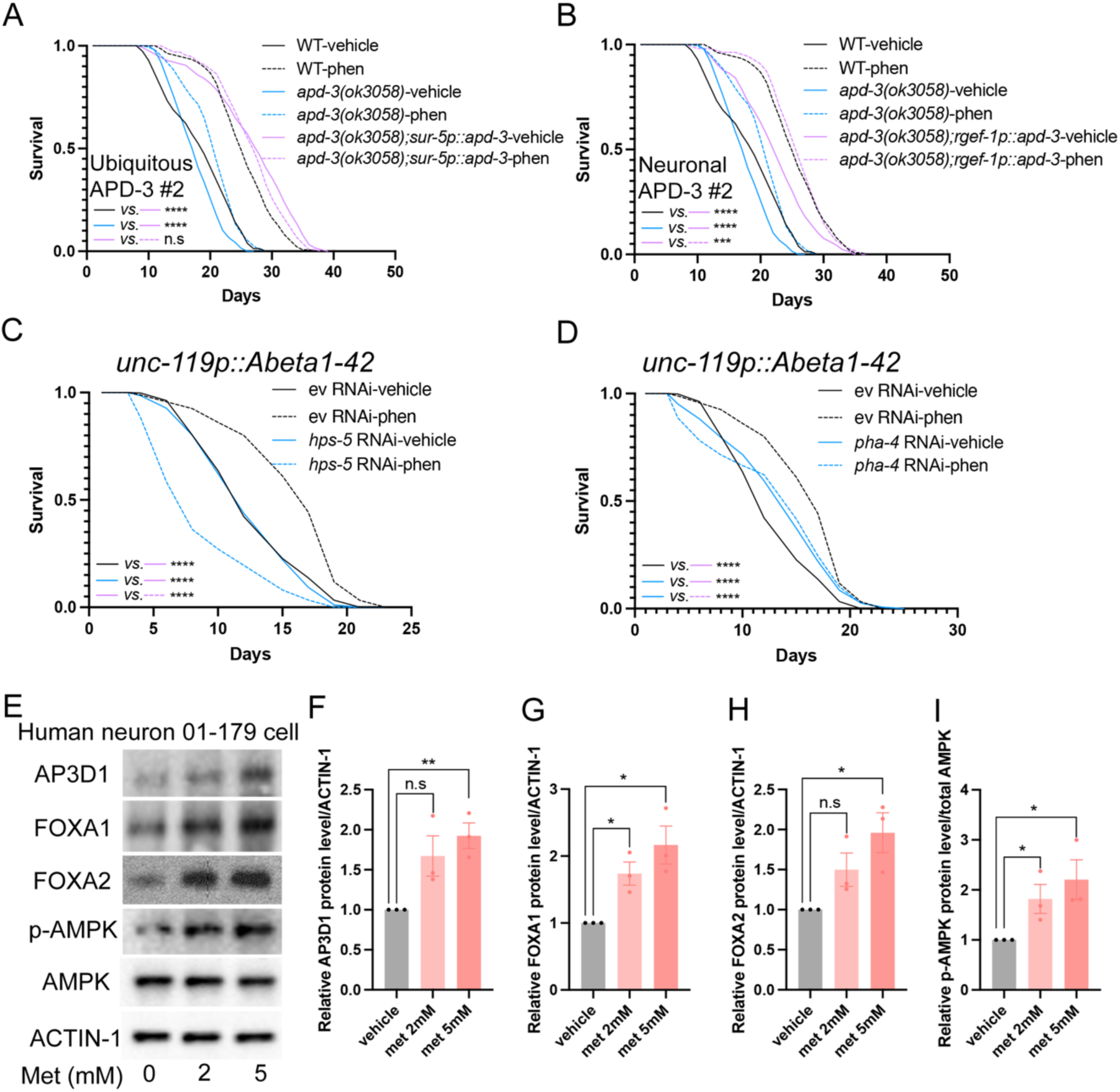
| Sensitivity to biguanide treatment is restored with ubiquitous and neuronal APD-3 expression. **a-b**, Replicate 2 of ubiquitous (**a**) and neuronal (**b**) APD-3 expression in *apd-3* mutants restoring biguanide-induced longevity. **c-d**, Biguanides extend Alzheimer’s disease model *C. elegans* lifespan but require the presence of LRO genes *hps-5* (**c**) and *pha-4* (**d**). **e-i**, Metformin increased expression of AP3D1 (**e-f**), FOXA1 (**e,g**), FOXA2 (**e,h**) and p-AMPK (**e,i**). Results are representative of 2–4 biological replicates (see also **Table S1** for tabular results and biological replicates). All bars indicate means and SD. *p < 0.05, **p < 0.01, ***p < 0.001, ****p < 0.0001.

**Extended Data Fig. 3.**
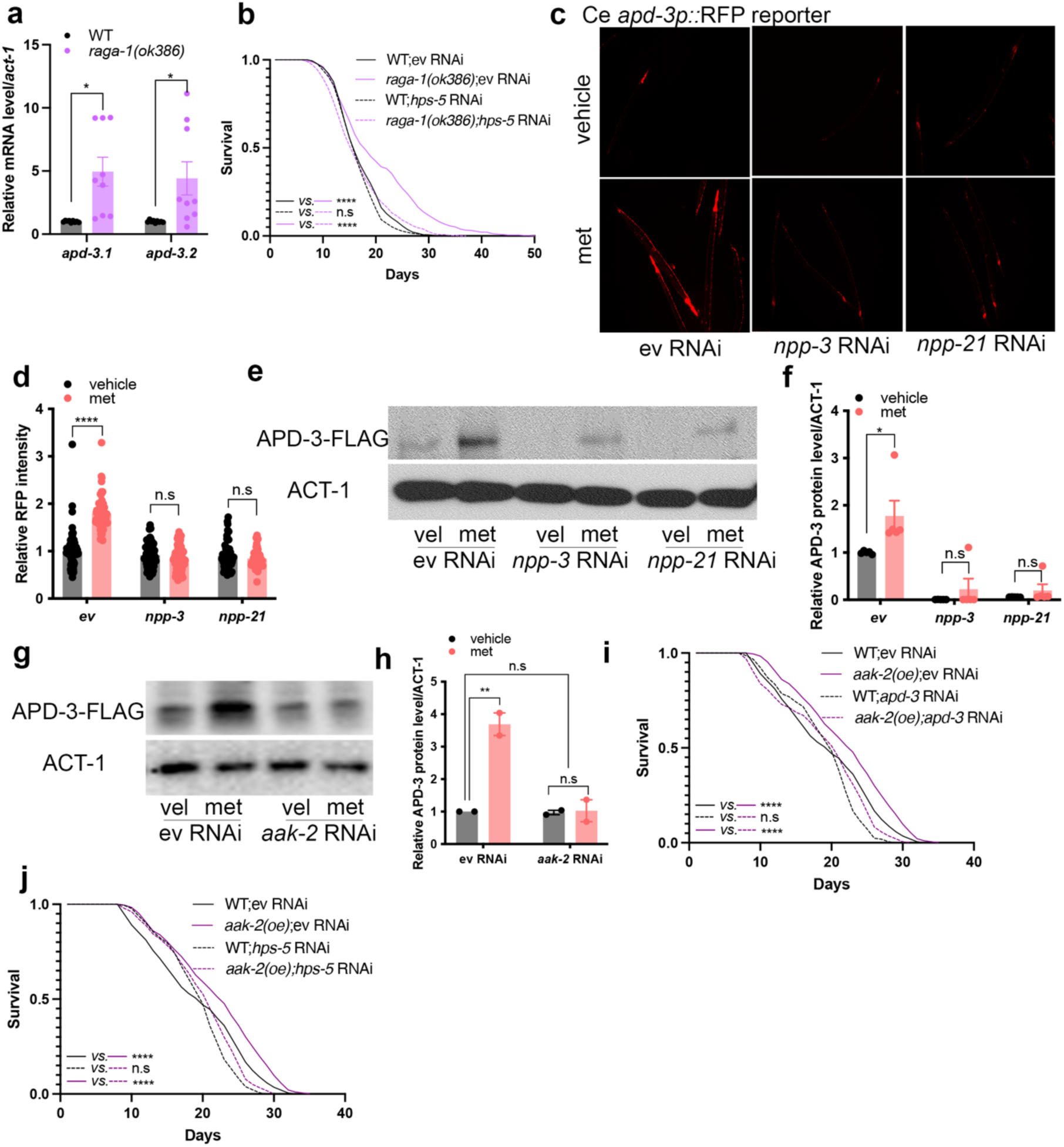
| CeTORC1, Nuclear Pore Complex, AMP-kinase and LRO genes function in the same pathway to mediate the response to metformin. **a**, *raga-1(ok386)* mutants increase apd-3 mRNA expression (two-way ANOVA). **b**, *hps-5* RNAi suppresses the pro-longevity effect of inhibition of CeTORC1 (*raga-1(ok386)*) (log-rank test). **c,d**, RNAi to Nuclear Pore Complex (*npp-3 or npp-21)* suppresses the *Ce apd-3* reporter induction in response to metformin treatment (two-way ANOVA). **e-h**, RNAi targeting the Nuclear Pore Complex (*npp-3 or npp-21)* or *aak-2* suppresses the effect of metformin (50 mM) on *Ce* APD-3 protein induction (two-way ANOVA). **i,j**, *Ce apd-3* and *hps-5* RNAi suppress the pro-longevity effect of *aak-2* overexpression (log-rank test). Results are representative of 2-5 biological replicates (see also **Table S1** for tabular results and biological replicates). All bars indicate means and SD. *p < 0.05, **p < 0.01, ***p < 0.001, ****p < 0.0001.

**Extended Data Fig. 4.**
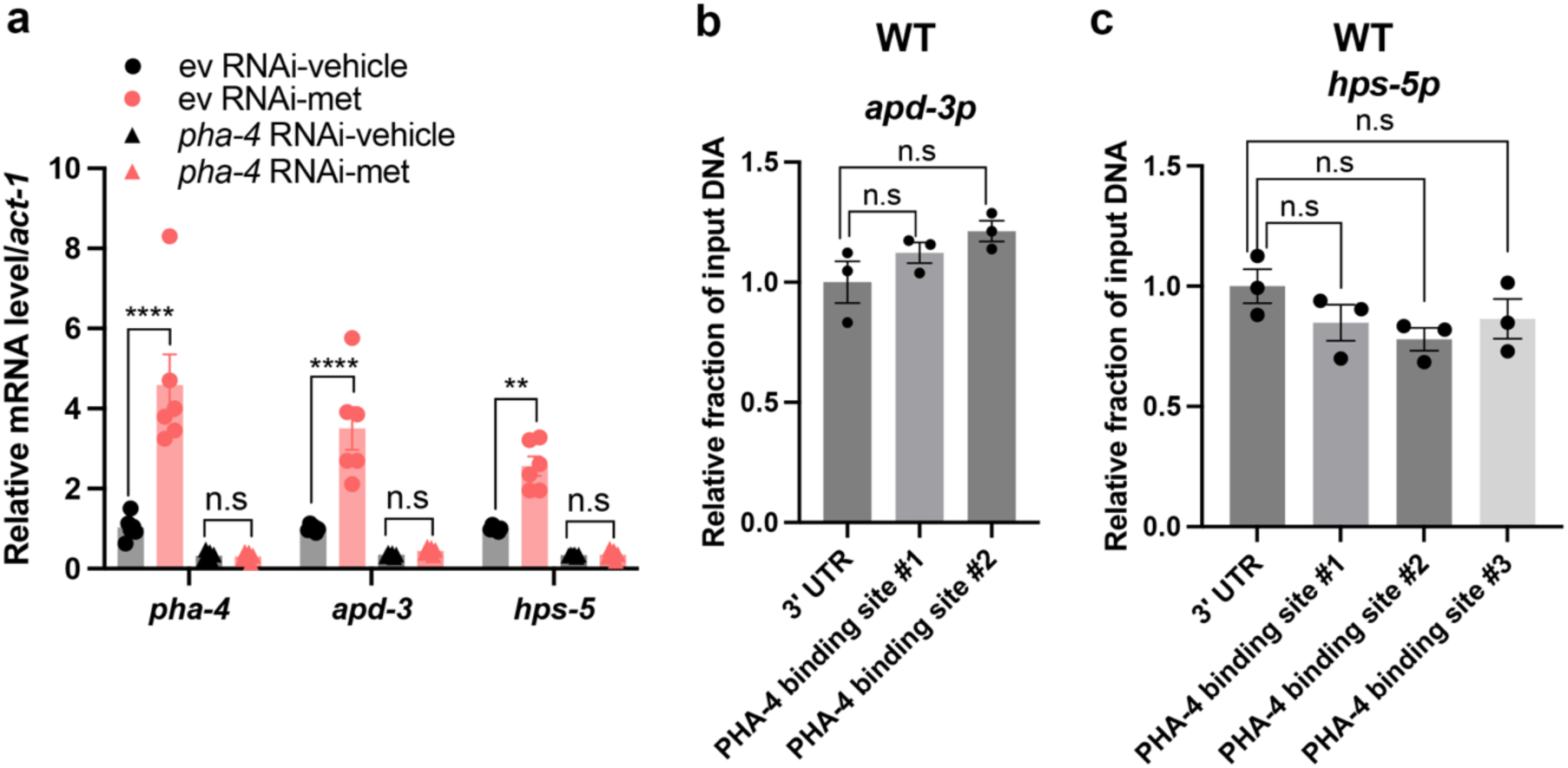
| The transcription factor PHA-4/FOXA is required for metformin- induced *Ce apd-3* expression and longevity in *C. elegans*. **a**, RNAi to *pha-4* eliminates metformin-induced *pha-4, apd-3 and hps-5* mRNA expression (two- way ANOVA). **b,c**, In wild-type animals, the expression of two *apd-3* promoter fragments was similar compared to the *apd-3* 3’UTR, and the expression of three *hps-5* promoter fragments was also similar compared to the *hps-5* 3’UTR (two-way ANOVA). Results are representative of 3 biological replicates. All bars indicate means and SD. *p < 0.05, **p < 0.01, ***p < 0.001, ****p < 0.0001.

**Extended Data Fig. 5.**
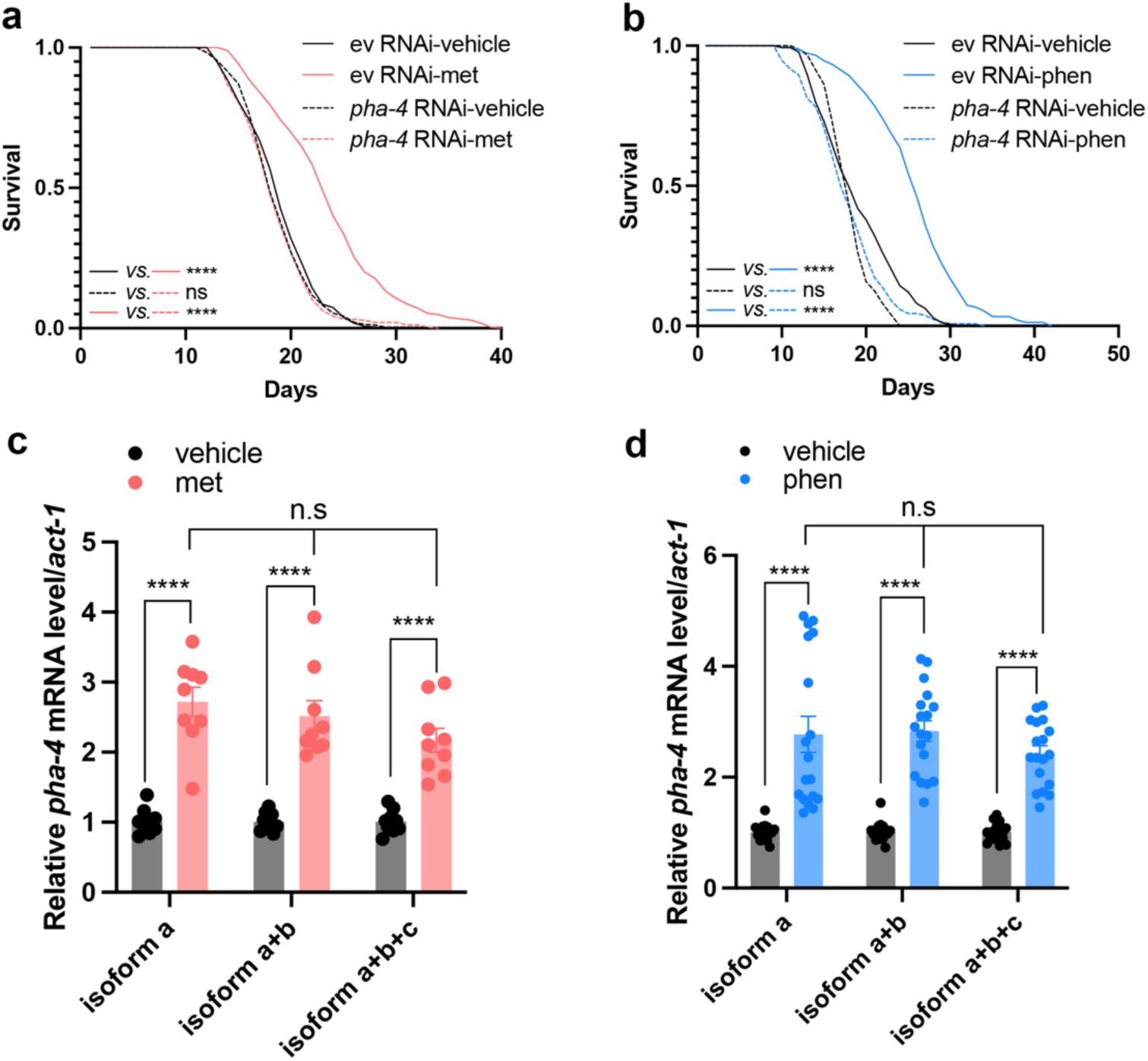
| Biguanides extend life span by increasing PHA-4 expression and activity **a,b**, RNAi to *pha-4* eliminates metformin- and phenformin- induced lifespan extension in *C. elegans* (log-rank test). **c,d**, Metformin and phenformin increase *pha-4* mRNA expression, especially isoform a of *pha-4* mRNA (two-way ANOVA). Results are representative of 3-4 biological replicates. All bars indicate means and SD. ****p < 0.0001.

**Extended Data Fig. 6.**
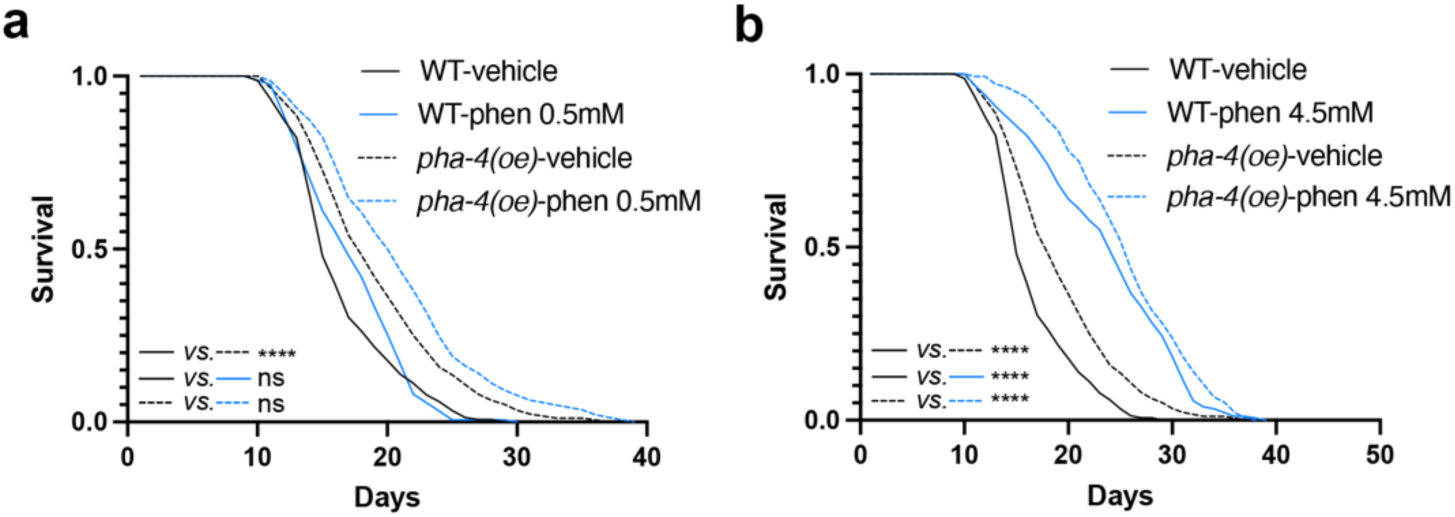
| Increased PHA-4 expression mimics the beneficial effects of biguanides and leads to hypersensitivity to biguanide treatment. **a**, Phenformin at 0.5 mM did not extend lifespan in wild-type animals but extended lifespan in *pha-4* overexpression animals with borderline significance (1.8 days of extension, *p* = 0.0541) (log-rank test). **b**, Phenformin at 4.5 mM increased lifespan in both wild-type and *pha-4* overexpression animals (log-rank test). Results are representative of 2 biological replicates. ****p < 0.0001.

**Extended Data Fig. 7.**
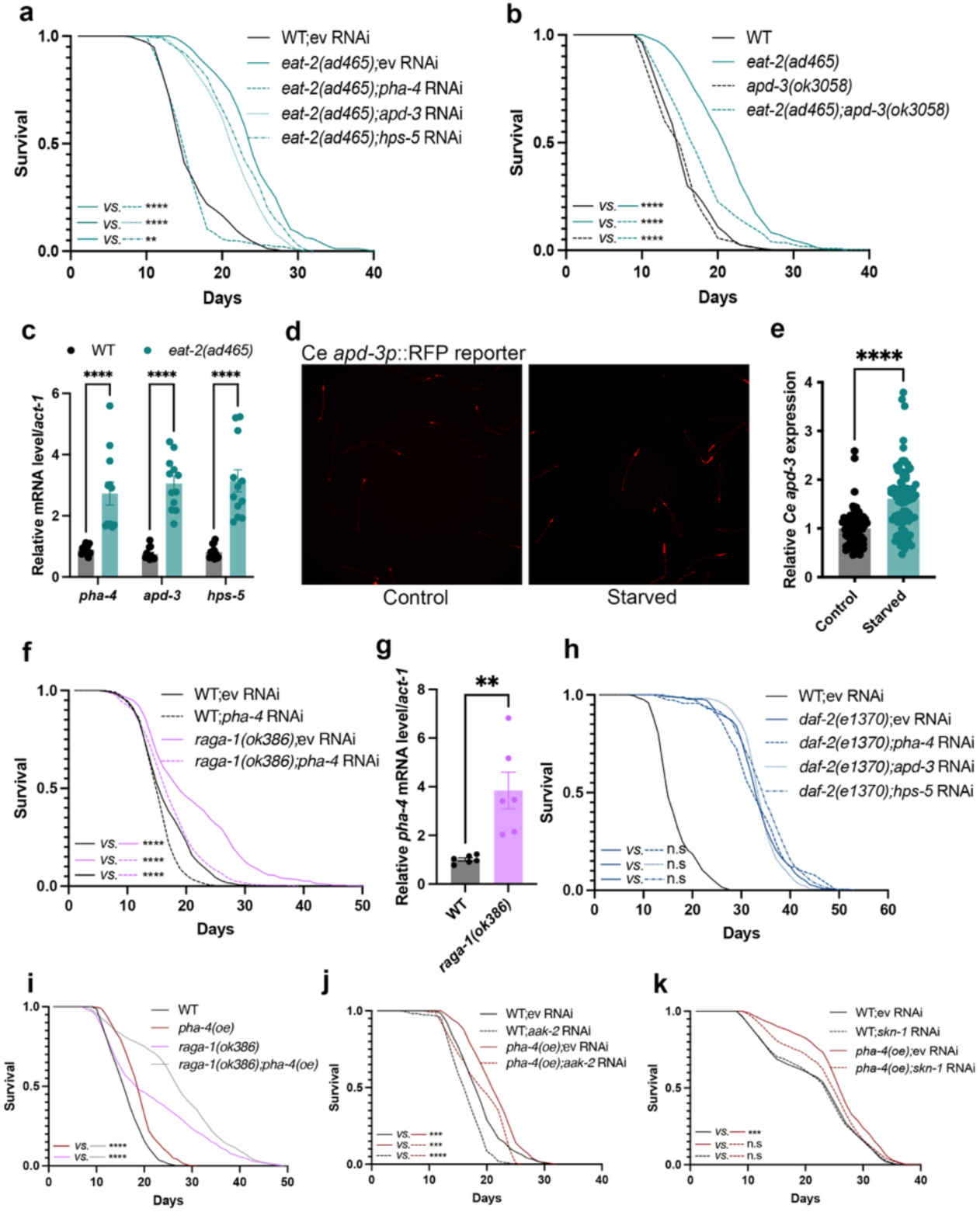
| PHA-4/FOXA and LRO genes are required for lifespan extension induced by dietary restriction and CeTORC1 inhibition, but not by the insulin-like signaling pathway. **a**, *eat-2(ad465)* extends lifespan in animals fed empty vector RNAi, but not in animals fed *pha-4* RNAi. *apd-3* and *hps-5* RNAi partially block the lifespan extension induced by *eat-2(ad465)* (log- rank test). **b**, The *apd-3(ok3058)* mutation blocks the lifespan extension induced by *eat- 2(ad465)* (log-rank test). **c**, *pha-4, apd-3* and *hps-5* mRNA expression is increased in *eat- 2(ad465)* mutants compared to wild-type (two-way ANOVA). **d,e**, Compared to control, starvation in M9 for 4 hours significantly increases Ce *apd-3p::RFP* reporter expression (Student’s t-test). **f**, *raga-1(ok386)* extends lifespan in animals fed empty vector RNAi, but not in animals fed *pha-4* RNAi (log-rank test). **g**, *pha-4* mRNA expression is increased in *raga- 1(ok386)* mutants compared to wild-type (Student’s t-test). **h**, *daf-2(e1370)* extends lifespan in animals fed empty vector, *pha-4*, *apd-3* and *hps-5* RNAi (log-rank test). **i**, *raga-1(ok386);pha- 4(oe)* animals outlive both *raga-1(ok386)* and *pha-4(oe)* animals (log-rank test). **j**, In *pha-4* overexpression animals, there is a parallel shift in lifespan when fed empty vector or *aak-2* RNAi compared to wild-type animals (log-rank test). **k**, *pha-4* overexpression extends lifespan in animals fed empty vector and *skn-1* RNAi (log-rank test). Results are representative of 3-4 biological replicates. All bars indicate means and SD. *p < 0.05, **p < 0.01, ***p < 0.001, ****p < 0.0001.

## REFERENCES

1. Zhao, Y. and R. Yue, Aging adipose tissue, insulin resistance, and type 2 diabetes. Biogerontology, 2024. 25(1): p. 53–69.

2. Zhang, Z., et al., Type 2 Diabetes Mellitus: A Metabolic Model of Accelerated Aging - Multi-Organ Mechanisms and Intervention Approaches. Aging Dis, 2025. 17(3): p. 1399– 1422.

3. Hu, C., Prevention of cardiovascular disease for healthy aging and longevity: A new scoring system and related "mechanisms-hallmarks-biomarkers". Ageing Res Rev, 2025. 107: p. 102727.

4. North, B.J. and D.A. Sinclair, The intersection between aging and cardiovascular disease. Circ Res, 2012. 110(8): p. 1097–108.

5. Braithwaite, D., et al., Cancer and aging: A call to action. Aging Cancer, 2022. 3(2): p. 87–94.

6. Sedrak, M.S. and H.J. Cohen, The Aging-Cancer Cycle: Mechanisms and Opportunities for Intervention. J Gerontol A Biol Sci Med Sci, 2023. 78(7): p. 1234–1238.

7. Vaiasicca, S., et al., Convergence between brain aging and Alzheimer’s disease: Focus on mitochondria. Mech Ageing Dev, 2024. 222: p. 112001.

8. Wilkins, H.M. and R.H. Swerdlow, Mitochondrial links between brain aging and Alzheimer’s disease. Transl Neurodegener, 2021. 10(1): p. 33.

9. Melzer, D., L.C. Pilling, and L. Ferrucci, The genetics of human ageing. Nat Rev Genet, 2020. 21(2): p. 88–101.

10. Fontana, L. and L. Partridge, Promoting health and longevity through diet: from model organisms to humans. Cell, 2015. 161(1): p. 106–118.

11. Zamboni, M., et al., Adipose tissue, diet and aging. Mech Ageing Dev, 2014. 136-137: p. 129–37.

12. Kulkarni, A.S., S. Gubbi, and N. Barzilai, Benefits of Metformin in Attenuating the Hallmarks of Aging. Cell Metab, 2020. 32(1): p. 15–30.

13. Yao, L., et al., The direct targets of metformin in diabetes and beyond. Trends Endocrinol Metab, 2025. 36(4): p. 364–372.

14. Yang, Y., et al., Metformin decelerates aging clock in male monkeys. Cell, 2024. 187(22): p. 6358–6378 e29.

15. Triggle, C.R., et al., Metformin: Is it a drug for all reasons and diseases? Metabolism, 2022. 133: p. 155223.

16. Bailey, C.J., Metformin: historical overview. Diabetologia, 2017. 60(9): p. 1566–1576.

17. Chaudhary, S. and A. Kulkarni, Metformin: Past, Present, and Future. Curr Diab Rep, 2024. 24(6): p. 119–130.

18. LaMoia, T.E. and G.I. Shulman, Cellular and Molecular Mechanisms of Metformin Action. Endocr Rev, 2021. 42(1): p. 77–96.

19. Foretz, M., et al., Metformin: from mechanisms of action to therapies. Cell Metab, 2014. 20(6): p. 953–66.

20. Ma, T., et al., Low-dose metformin targets the lysosomal AMPK pathway through PEN2. Nature, 2022. 603(7899): p. 159–165.

21. Halabitska, I., et al., Metformin in Antiviral Therapy: Evidence and Perspectives. Viruses, 2024. 16(12).

22. Bai, B. and H. Chen, Metformin: A Novel Weapon Against Inflammation. Front Pharmacol, 2021. 12: p. 622262.

23. Buczynska, A., et al., Examining the clinical relevance of metformin as an antioxidant intervention. Front Pharmacol, 2024. 15: p. 1330797.

24. Galal, M.A., et al., Metformin: A Dual-Role Player in Cancer Treatment and Prevention. Int J Mol Sci, 2024. 25(7).

25. Onken, B. and M. Driscoll, Metformin induces a dietary restriction-like state and the oxidative stress response to extend C. elegans Healthspan via AMPK, LKB1, and SKN-1. PLoS One, 2010. 5(1): p. e8758.

26. Anisimov, V.N., et al., Metformin slows down aging and extends life span of female SHR mice. Cell Cycle, 2008. 7(17): p. 2769–73.

27. Bridges, H.R., et al., Structural basis of mammalian respiratory complex I inhibition by medicinal biguanides. Science, 2023. 379(6630): p. 351–357.

28. Weinberg, S.E. and N.S. Chandel, Targeting mitochondria metabolism for cancer therapy. Nat Chem Biol, 2015. 11(1): p. 9–15.

29. Dresser, M.J., et al., Interactions of n-tetraalkylammonium compounds and biguanides with a human renal organic cation transporter (hOCT2). Pharm Res, 2002. 19(8): p. 1244–7.

30. Wang, D.S., et al., Involvement of organic cation transporter 1 in hepatic and intestinal distribution of metformin. J Pharmacol Exp Ther, 2002. 302(2): p. 510–5.

31. Sogame, Y., et al., A comparison of uptake of metformin and phenformin mediated by hOCT1 in human hepatocytes. Biopharm Drug Dispos, 2009. 30(8): p. 476–84.

32. Garcia Rubino, M.E., et al., Phenformin as an Anticancer Agent: Challenges and Prospects. Int J Mol Sci, 2019. 20(13).

33. Di Magno, L., et al., Phenformin Inhibits Hedgehog-Dependent Tumor Growth through a Complex I-Independent Redox/Corepressor Module. Cell Rep, 2020. 30(6): p. 1735–1752 e7.

34. Vara-Ciruelos, D., et al., Phenformin, But Not Metformin, Delays Development of T Cell Acute Lymphoblastic Leukemia/Lymphoma via Cell-Autonomous AMPK Activation. Cell Rep, 2019. 27(3): p. 690–698 e4.

35. Wang, Y., et al., Metformin Improves Mitochondrial Respiratory Activity through Activation of AMPK. Cell Rep, 2019. 29(6): p. 1511–1523 e5.

36. Apostolova, N., et al., Mechanisms of action of metformin in type 2 diabetes: Effects on mitochondria and leukocyte-endothelium interactions. Redox Biol, 2020. 34: p. 101517.

37. Feng, J., et al., Mitochondria as an important target of metformin: The mechanism of action, toxic and side effects, and new therapeutic applications. Pharmacol Res, 2022. 177: p. 106114.

38. Trisal, A. and A.K. Singh, Clinical Insights on Caloric Restriction Mimetics for Mitigating Brain Aging and Related Neurodegeneration. Cell Mol Neurobiol, 2024. 44(1): p. 67.

39. Xu, Z., et al., Metformin Attenuates Inflammation and Fibrosis in Thyroid-Associated Ophthalmopathy. Int J Mol Sci, 2022. 23(24).

40. Yang, L., et al., SIRT1 signaling pathways in sarcopenia: Novel mechanisms and potential therapeutic targets. Biomed Pharmacother, 2024. 177: p. 116917.

41. Li, M., et al., Effect of metformin on the epigenetic age of peripheral blood in patients with diabetes mellitus. Front Genet, 2022. 13: p. 955835.

42. De Haes, W., et al., Metformin promotes lifespan through mitohormesis via the peroxiredoxin PRDX-2. Proc Natl Acad Sci U S A, 2014. 111(24): p. E2501–9.

43. El-Mir, M.Y., et al., Dimethylbiguanide inhibits cell respiration via an indirect effect targeted on the respiratory chain complex I. J Biol Chem, 2000. 275(1): p. 223–8.

44. Vial, G., D. Detaille, and B. Guigas, Role of Mitochondria in the Mechanism(s) of Action of Metformin. Front Endocrinol (Lausanne), 2019. 10: p. 294.

45. Weir, H.J., et al., Dietary Restriction and AMPK Increase Lifespan via Mitochondrial Network and Peroxisome Remodeling. Cell Metab, 2017. 26(6): p. 884–896 e5.

46. Li, S., et al., Environmental factors capable of broadly interfering with nutritional lifespan extension paradigms. iScience, 2025. 28(7): p. 112827.

47. Howell, J.J., et al., Metformin Inhibits Hepatic mTORC1 Signaling via Dose-Dependent Mechanisms Involving AMPK and the TSC Complex. Cell Metab, 2017. 25(2): p. 463– 471.

48. Kalender, A., et al., Metformin, independent of AMPK, inhibits mTORC1 in a rag GTPase-dependent manner. Cell Metab, 2010. 11(5): p. 390–401.

49. Wu, L., et al., *An Ancient,* Unified Mechanism for Metformin Growth Inhibition in C. elegans and Cancer. Cell, 2016. 167(7): p. 1705–1718 e13.

50. Cabreiro, F., et al., Metformin retards aging in C. elegans by altering microbial folate and methionine metabolism. Cell, 2013. 153(1): p. 228–39.

51. Pryor, R., et al., Host-Microbe-Drug-Nutrient Screen Identifies Bacterial Effectors of Metformin Therapy. Cell, 2019. 178(6): p. 1299–1312 e29.

52. Cedillo, L., et al., Ether lipid biosynthesis promotes lifespan extension and enables diverse pro-longevity paradigms in Caenorhabditis elegans. Elife, 2023. 12.

53. Chen, J., et al., Metformin extends C. elegans lifespan through lysosomal pathway. Elife, 2017. 6.

54. Papini, N., P. Giussani, and C. Tringali, Metformin Lysosomal Targeting: A Novel Aspect to Be Investigated for Metformin Repurposing in Neurodegenerative Diseases? Int J Mol Sci, 2024. 25(16).

55. Marks, M.S., H.F. Heijnen, and G. Raposo, Lysosome-related organelles: unusual compartments become mainstream. Curr Opin Cell Biol, 2013. 25(4): p. 495–505.

56. Hajdu, G., et al., Lysosome-related organelles promote stress and immune responses in C. elegans. Commun Biol, 2023. 6(1): p. 936.

57. Tse-Kang, S.Y., et al., Intestinal immunity in C. elegans is activated by pathogen effector- triggered aggregation of the guard protein TIR-1 on lysosome-related organelles. Immunity, 2024. 57(10): p. 2280–2295 e6.

58. Hermann, G.J., et al., C. elegans BLOC-1 functions in trafficking to lysosome-related gut granules. PLoS One, 2012. 7(8): p. e43043.

59. Delahaye, J.L., et al., Caenorhabditis elegans HOPS and CCZ-1 mediate trafficking to lysosome-related organelles independently of RAB-7 and SAND-1. Mol Biol Cell, 2014. 25(7): p. 1073–96.

60. Hermann, G.J., et al., Genetic analysis of lysosomal trafficking in Caenorhabditis elegans. Mol Biol Cell, 2005. 16(7): p. 3273–88.

61. Barrett, A. and G.J. Hermann, A Caenorhabditis elegans Homologue of LYST Functions in Endosome and Lysosome-Related Organelle Biogenesis. Traffic, 2016. 17(5): p. 515– 35.

62. Shim, J. and J. Lee, The AP-3 clathrin-associated complex is essential for embryonic and larval development in Caenorhabditis elegans. Mol Cells, 2005. 19(3): p. 452–7.

63. Gerstbrein, B., et al., In vivo spectrofluorimetry reveals endogenous biomarkers that report healthspan and dietary restriction in Caenorhabditis elegans. Aging Cell, 2005. 4(3): p. 127–37.

64. Kim, Y.C. and K.L. Guan, mTOR: a pharmacologic target for autophagy regulation. J Clin Invest, 2015. 125(1): p. 25–32.

65. Sahoo, G., et al., Insights into the electrochemical capacitor performance of transition metal-vertical graphene nanosheet hybrid electrodes. Phys Chem Chem Phys, 2019. 21(45): p. 25196–25205.

66. Smith, H.J., et al., Neuronal mTORC1 inhibition promotes longevity without suppressing anabolic growth and reproduction in C. elegans. PLoS Genet, 2023. 19(9): p. e1010938.

67. Blackwell, T.K., et al., TOR Signaling in Caenorhabditis elegans Development, Metabolism, and Aging. Genetics, 2019. 213(2): p. 329–360.

68. Sheaffer, K.L., D.L. Updike, and S.E. Mango, The Target of Rapamycin pathway antagonizes pha-4/FoxA to control development and aging. Curr Biol, 2008. 18(18): p. 1355–64.

69. Chen, D. and D.L. Riddle, Function of the PHA-4/FOXA transcription factor during C. elegans post-embryonic development. BMC Dev Biol, 2008. 8: p. 26.

70. Panowski, S.H., et al., PHA-4/Foxa mediates diet-restriction-induced longevity of C. elegans. Nature, 2007. 447(7144): p. 550–5.

71. Wu, J., et al., PHA-4/FoxA senses nucleolar stress to regulate lipid accumulation in Caenorhabditis elegans. Nat Commun, 2018. 9(1): p. 1195.

72. Walker, Z., et al., PHA-4/FoxA controls the function of pharyngeal and extrapharyngeal enteric neurons in C. elegans. Genes Dev, 2026. 40(5-6): p. 366–383.

73. Lim, C.Y., et al., SAMS-1 coordinates HLH-30/TFEB and PHA-4/FOXA activities through histone methylation to mediate dietary restriction-induced autophagy and longevity. Autophagy, 2023. 19(1): p. 224–240.

74. Smith-Vikos, T., et al., MicroRNAs mediate dietary-restriction-induced longevity through PHA-4/FOXA and SKN-1/Nrf transcription factors. Curr Biol, 2014. 24(19): p. 2238–46.

75. Pandit, A., et al., PHA-4/FOXA-regulated microRNA feed forward loops during Caenorhabditis elegans dietary restriction. Aging (Albany NY), 2014. 6(10): p. 835–55.

76. Folick, A., et al., *Aging.* Lysosomal signaling molecules regulate longevity in Caenorhabditis elegans. Science, 2015. 347(6217): p. 83–6.

77. Sun, Y., et al., Lysosome activity is modulated by multiple longevity pathways and is important for lifespan extension in C. elegans. Elife, 2020. 9.

78. Morris, C., et al., Function and regulation of the Caenorhabditis elegans Rab32 family member GLO-1 in lysosome-related organelle biogenesis. PLoS Genet, 2018. 14(11): p. e1007772.

79. Ferguson, S.M., Neuronal lysosomes. Neurosci Lett, 2019. 697: p. 1–9.

80. Riera, C.E. and A. Dillin, Emerging Role of Sensory Perception in Aging and Metabolism. Trends Endocrinol Metab, 2016. 27(5): p. 294–303.

81. Savini, M., et al., Lysosome lipid signalling from the periphery to neurons regulates longevity. Nat Cell Biol, 2022. 24(6): p. 906–916.

82. Imanikia, S., et al., Neuronal XBP-1 Activates Intestinal Lysosomes to Improve Proteostasis in C. elegans. Curr Biol, 2019. 29(14): p. 2322–2338 e7.

83. Matai, L., et al., Dietary restriction improves proteostasis and increases life span through endoplasmic reticulum hormesis. Proc Natl Acad Sci U S A, 2019. 116(35): p. 17383– 17392.

84. Pernicova, I. and M. Korbonits, Metformin--mode of action and clinical implications for diabetes and cancer. Nat Rev Endocrinol, 2014. 10(3): p. 143–56.

85. Valencia, W.M., et al., Metformin and ageing: improving ageing outcomes beyond glycaemic control. Diabetologia, 2017. 60(9): p. 1630–1638.

86. Zhang, T., et al., The Anti-Aging Mechanism of Metformin: From Molecular Insights to Clinical Applications. Molecules, 2025. 30(4).

87. Aksoz, E., B.A. Akyol, and O. Korkut, The role of the cholinergic system in the memory- protecting effects of metformin in a model of scopolamine-induced memory impairment in aged rats. Behav Brain Res, 2024. 466: p. 114978.

88. Zhou, J.B., et al., Impact of antidiabetic agents on dementia risk: A Bayesian network meta-analysis. Metabolism, 2020. 109: p. 154265.

89. Samaras, K., et al., Metformin Use Is Associated With Slowed Cognitive Decline and Reduced Incident Dementia in Older Adults With Type 2 Diabetes: The Sydney Memory and Ageing Study. Diabetes Care, 2020. 43(11): p. 2691–2701.

90. Sun, M., et al., Metformin in elderly type 2 diabetes mellitus: dose-dependent dementia risk reduction. Brain, 2024. 147(4): p. 1474–1482.

91. Ahsan, F.M., et al., Reductive death is averted by a conserved de novo lipogenic switch. Mol Cell, 2026. 86(13): p. 2539–2559 e13.

